# Anatomically Segregated Chemical and Electrical Synapses Become Coupled Through Axon Regeneration

**DOI:** 10.64898/2026.12.21.775577

**Authors:** Dhyey Vyas, Sibaram Behera, Atal Vats, Badal Singh Chauhan, Pallavi Singh, Sandhya Koushika, Abhishek Bhattacharya, Anindya Ghosh-Roy

## Abstract

A single neuron can coordinate functional connectivity across neural circuits by forming chemical and electrical synapses with different postsynaptic partners. How chemical and electrical synapses act in concert to drive appropriate behavioral output remains poorly understood. In this study, we utilized a simple neural circuit for touch sensation involving the posterior lateral microtubule neuron PLM in *C. elegans* to address this question. We optically stimulated the PLM neuron expressing redshifted Channelrhodopsin and imaged the genetically encoded calcium sensor GCaMP in PVC and AVA neurons postsynaptic to PLM. We found that optical stimulation of the PLM cell body activates the PVC neuron through a well-characterized electrical synapse, while it simultaneously inhibits the AVA neuron through an inhibitory chemical synapse. The PLM-AVA chemical synapse relies on glutamate-gated chloride channels AVR-14 and GLC-4 in the AVA neuron. In the absence of AVR-14, PLM-PVC electrical communication is unaffected. Loss of chloride-gated neurotransmission between PLM and AVA through the PLM synaptic branch perturbs the chemical synapse’s pausing action on backward movement. Axotomy near the PLM cell body affects neurotransmission at both synapse types, and transmission is regained with successful regeneration. Interestingly, when the proximal axon rewires at an ectopic location along the ventral cord, the components of both chemical and electrical synapses are localised along the ventral nerve cord, making the connections hyperactive. While loss of the chloride-gated channel AVR-14 is dispensable for PLM-PVC electrical activity before injury, it becomes essential for re-establishing PLM-PVC communication during regeneration. Our findings indicate that the chemical synapse plays an active role in the homeostatic maintenance and injury-induced repair of the electrical synapse.

**Highlights:**

▯ PLM neuron in *C. elegans* inhibits AVA interneuron through the glutamate-gated chloride channel AVR-14
▯ PLM-AVA chemical and PLM-PVC electrical synapses play distinct roles in touch sensation
▯ Communication through both the chemical and electrical synapses is restored through axon regeneration
▯ Chemical transmission drives electrical synapse remodelling during functional recovery

## Introduction

To execute precise behaviours, neurons form spatially restricted chemical and electrical synapses with other neurons and non-neuronal tissues, such as muscle. Synaptic locations are critical for chemical and ionic conduction between neurons or target tissues (Williams and Stuart, 2002). A single neuron usually harbours multiple synapses, which can be spatially apart or closely associated and influence each other’s functions (Rash et al., 2015, Baptista et al., 2010). Coordinated activity across multiple connections is highly relevant to neural circuit development and function (Gibson et al., 1999, Smith and Pereda, 2003). For example, in the mouse cortex, weakening electrical coupling alters GABAergic microcircuit formation and changes other synaptic inputs, pointing to a developmental interplay between the two modes of connectivity (Yao et al., 2016)..

Sensory-motor reflex circuits comprising sensory neurons, interneurons, and motor neurons contain both chemical and electrical synapses (Nicholls and Purves, 1972). Fast-acting Gap junctions allow reflex action during escape behaviours in animals (Augustin et al., 2019, Allen and Murphey, 2007). Drosophila escape circuits involving visual input-driven jump responses (Allen and Murphey, 2007), Zebrafish escape circuits involving mechanical stimuli, and mouse spinal reflexes (Bautista et al., 2014) show examples of mixed synapses. In the *C. elegans* escape circuit, the AVA interneuron and downstream motor neurons form a mixed electrical-chemical synapse, and disrupting either component causes defective behaviour (Liu et al., 2017).

It is not entirely clear how a single neuron processes chemical and electrical information flow simultaneously, or how this affects the animal’s physiological behaviours. It is also unclear how the coordination between multiple synapses changes as an animal ages. Can an injured neuron successfully rebuild its synapses in adulthood? Can the coordination between different synapses be re-established after successful axon regeneration, or do other forms of plasticity in the neuron lead to functional recovery? These questions are difficult to address in vivo, as a single behaviour often results from thousands of interconnected neurons in most model organisms.

*C. elegans*, a transparent nematode with a fully annotated nervous system of 302 neurons, has six touch receptor neurons that are required for sensing gentle touch stimuli as well as plate-tap responses (Chalfie et al., 2014, Chalfie and Sulston, 1981, Chalfie et al., 1985, Wicks and Rankin, 1995). Two bilaterally symmetric pairs of neurons are positioned anterior to the vulva (ALML and ALMR) and in the tail region (PLML and PLMR, Fig. 1A). These neuronal pairs predominantly regulate behavioural responses to anterior and posterior mechanical touch stimuli. Mechanical stimulation of touch receptor neurons induces a withdrawal response, governed by a reflex circuit involving touch neurons, interneurons, and motor neurons. Touch neurons convey a gentle touch sensory response to motor neurons through interneurons (Fig. 1A). AVA and AVD interneurons are associated with backward movement, while AVB and PVC facilitate forward locomotion. Touch receptor neurons form gap junctions with these interneurons to initiate movement away from the stimulus; anterior touch neurons primarily connect with AVD, whereas posterior touch neurons connect with PVC. To prevent simultaneous activation of both forward and backward responses, anterior and posterior touch neurons are also proposed to form inhibitory glutamatergic synapses with interneurons associated with the opposite movement direction (Fig. 1A). For example, the ALM neuron forms a gap junction with AVD through the hemichannel subunits UNC-7, UNC-9, and INX-1(He et al., 2026). ALM also forms an inhibitory chemical synapse to PVC, involving glutamate-gated chloride channels GLC-4 and AVR-15. Both the electrical (ALM-AVD) and chemical (ALM-PVC) synapses are physically present in the same location in ALM along the nerve ring, and without the functional chemical synapse, the electrical synapse is dysfunctional (He et al., 2026).

**Fig 1:**
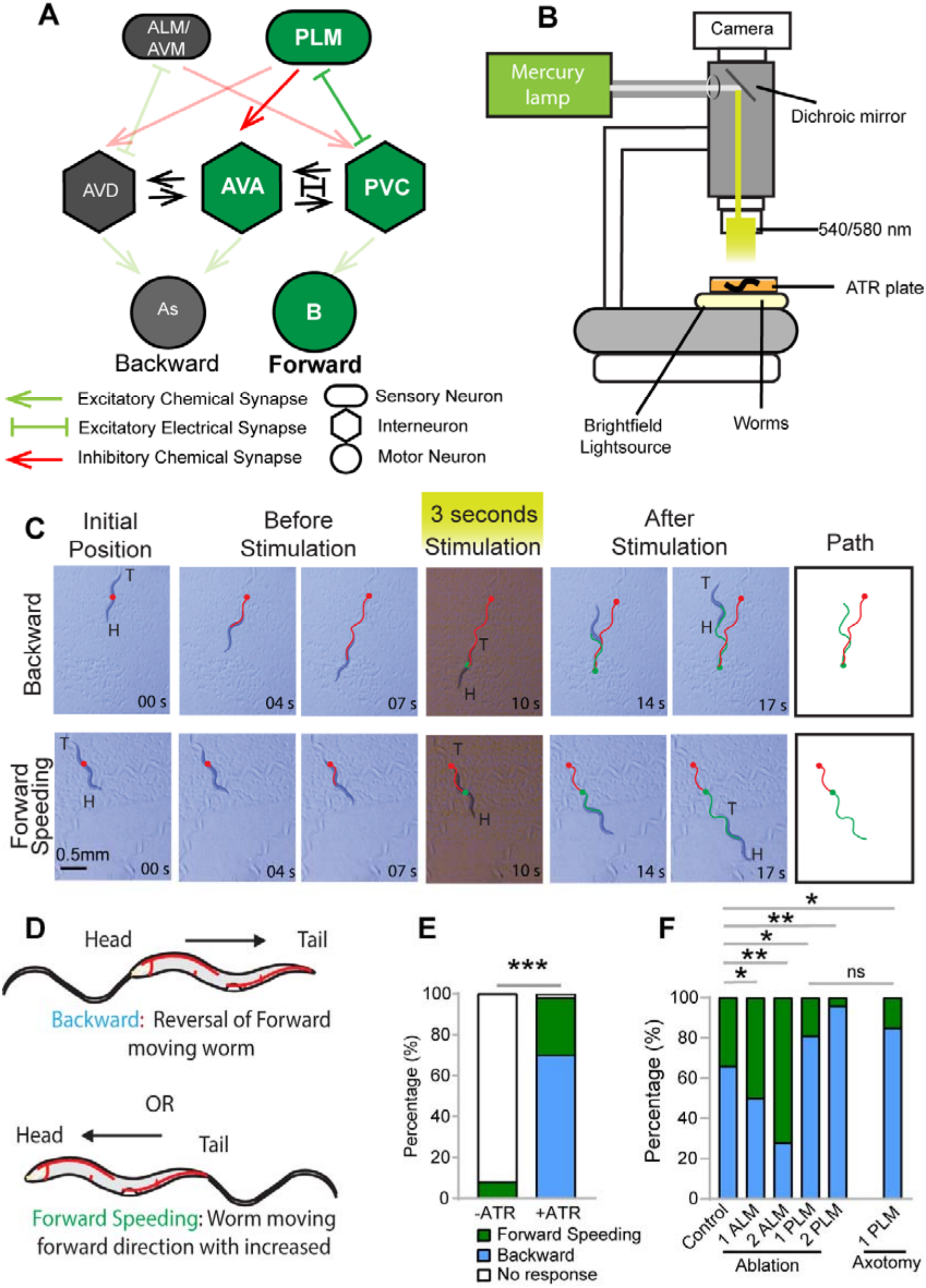
Optogenetic stimulation of Chrismon-expressing anterior and posterior touch neurons elicits backward and forward-speeding responses, respectively. A) Illustration of neuronal connections involving gentle touch sensation. The Posterior Lateral Microtubule (PLM) neuron, downstream interneurons, and motor neurons are highlighted in green. B) The setup for the whole-field optogenetics cum behavioural assay. Freely moving animals expressing *shrIs3* [*mec-4p*::Chrimson: SL2:mCherry] were illuminated for 3 s with 560 nm light. Locomotion was recorded 10 seconds prior to the light stimulation, during the 3 seconds duration of stimulation, and recording was continued for 7 seconds post-stimulation. C) Montage of time frames and reconstructed paths before, during, and after stimulation, showing backwards and forward-speeding response. H and T indicate head and tail. D) Trajectories for the backward and forward-speeding response: 1) ‘Backward’ response is denoted when a head-forward-moving worm reverses its direction to tail-forward, and 2) ‘Forward speeding’ is acceleration of a head-forward-moving worm. E) The bar graph present percentage of worm showing ‘Backwards’ and ‘Forward speeding’ responses following whole-field stimulation of worms on NGM plates with or without ATR (all-trans retinal), N = biological replicates, 3, n= number of worms, 17-20. F) Bar graph present percentage of worms showing different responses after laser ablation of ALM or PLM neurons, and axotomy of one PLM neurite. Axotomy was performed 50 μm from the cell body. N = 3, n = 31-34. Statistics, Chi-square test; p-value: * <0.05; p-value: ** <0.001; p-value: *** <0.0001.

Similarly, the PLM neuron forms an electrical synapse with PVC near the PLM cell body through the hemichannel subunits UNC-7, UNC-9, and INX-1 (Bhattacharya et al., 2019, Taylor et al., 2021, White et al., 1986, Vats et al., 2026), and it also forms a chemical synapse to AVA, which is 250 m away from the electrical synapse. The molecular components of pre- and post-synaptic receptors for this synapse are not yet identified. While the PLM-PVC electrical synapse reverses the backwards-moving worm to the forward direction upon the application of a touch stimulus, the function of the PLM-AVA chemical synapse in touch response remains elusive.

Also, after axotomy of the PLM anterior neurite, the injured proximal end regrows, restoring lost touch sensation in cases of Self-fusion and Ventral targeting regeneration events (Abay et al., 2017, Basu et al., 2021, Basu et al., 2017). This raises an important question: how are electrical and chemical synapses remodelled during axon regeneration? How is the electrical connection involving INX-1 and UNC9/UNC-7 hemi channels between PLM and PVC affected by axonal injury and rewiring events? A considerable portion of regrowth is directed toward the ventral nerve cord, stimulating the formation of an ectopic synapse-like structure with presynaptic enrichment of RAB-3 and electron-dense vesicles (Basu et al., 2021, Ghosh-Roy et al., 2010). Although this ventral rewiring of the injured PLM axon strongly correlates with functional recovery in touch response, there is no evidence that regenerated PLM axons re-form chemical synapses with AVA. It is also unclear whether the molecular machinery of chemical synapses before injury and after regeneration is shared.

Here, to study the functional connectivity of PLM with the interneurons, we used a genetically encoded Calcium indicator (GCaMP) (Nakai et al., 2001) in the interneurons PVC and AVA, and to enable tight optical control over these synapses through the excitation of PLM neuron, red-shifted channelrhodopsin-Chrimson (Schild and Glauser, 2015) is expressed in touch neurons. We found that optogenetic stimulation of the PLM cell body simultaneously excites PVC through hemichannel subunits INX-1/UNC-9 and inhibits AVA via the glutamate-gated chloride channel AVR-14. Although the PLM-AVA chemical synapse in the posterior touch response is passive, the PLM-AVA connection’s role in inhibiting backward movement upon touch becomes apparent when the electrical synapse between PLM and PVC is inhibited. The electrical and chemical synapses can function independently before injury. However, without the glutamate-gated channel AVR-14 or the glutamate-packaging enzyme EAT-4, recovery of PLM-PVC electrical synapse function is severely compromised during PLM axon regeneration. Additionally, components of both the glutamate-gated chemical synapse and hemichannel subunits reappear at ectopic locations along the ventral nerve cord at the ends of the regenerated proximal axon. Our study indicates that the chemical synapse in PLM plays a role in both quality control and remodelling of the electrical synapse during regeneration, providing plasticity in touch-circuit performance.

## Results

### Chrimson-expressing ALM and PLM neurons elicit reversal and forward speeding responses, respectively, on whole-field optical stimulation

In order to access the activity of the chemical and electrical synapses that PLM makes with AVA and PVC neurons, respectively (Fig. 1A), we expressed red-shifted Channelrhodopsin Chrimson (Fig. S1A) (Deisseroth and Hegemann, 2017, Schild and Glauser, 2015, Husson et al., 2013) in the PLM neuron and GCaMP in AVA/PVC. To reliably use this system for optogenetics-driven GCaMP imaging, we first wanted to test whether light stimulation of worms expressing Chrimson in TRNs would reliably drive the sensory-motor behaviour associated with the PLM neuron (Leifer et al., 2011). Classical cell ablation analyses suggest that ALMs drive the anterior touch response and PLMs the posterior touch response (Chalfie et al., 1985). ; When freely moving worms expressing Chrimson in TRNs undergo whole-field stimulation under 560 nm light, 70% of worms reverse, showing a backwards response, whereas 30% speed up in the forward direction (Nagel et al., 2005, Leifer et al., 2011). In particular, stimulation of the anterior part of the worm drives a backward response, and that of the posterior part drives a forward response (Nagel et al., 2005, Leifer et al., 2011).

When we performed a whole-field stimulation of worms expressing Chrimson in TRNs, using a 540–580 nm wavelength range (Fig. 1B), we saw two types of responses: 1) Backward: Usually, a head-forward-moving worm reverses its direction to backward, and 2) Forward-speeding: acceleration of a head-forward-moving worm (Fig. 1C-D, Fig. S1A, Video S1). We observed a reversal-dominated (backward) response, with 2/3 of worms showing a backward reversal response and the rest showing a forward-speeding response (Fig. 1E). Notably, eyelash stimulus-related gentle-touch response behaviour was unaffected by Chrimson expression in the TRN (Fig. S1B). The % backward response was reduced when we ablated the ALMs with laser (Fig. 1F), with an equivalent increase in ‘forward-speeding’ percentage (Fig. 1F). Conversely, the percentage of ‘forward-speeding’ decreased upon PLM neuron ablation (Fig. 1F), validating that ALMs drive backward response and PLMs drive forward-speeding response. We also observed a similar reduction in the % ‘forward-speeding’ response in worms with axotomized PLM neurons (Fig. 1F).

We conclude that worms expressing Chrimson in TRNs drive PLM- and ALM-neuron-specific behaviours upon whole-field stimulation. Therefore, imaging calcium responses in AVA and PVC neurons with a genetically encoded GCaMP sensor after PLM neuron stimulation would be informative for understanding how PLM communicates with AVA and PVC.

### Optogenetic stimulation of the PLM neuron leads to simultaneous inhibition of AVA and activation of the PVC neuron

It was previously established through electron microscopy studies that the PLM neuron forms a chemical synapse with AVA and a gap junction with PVC (Chalfie et al., 1985, White et al., 1986) (illustration in Fig. 1A & Fig. 2A). Laser ablation studies indicated that the chemical synapse between PLM and AVA may be inhibitory (Chalfie et al., 1985, Wicks and Rankin, 1995). Similarly, the electrical synapse between PLM and PVC neurons may be excitatory in nature (Chalfie et al., 1985, Vats et al., 2026). To study the communication through these synapses, we measured the fluorescence dynamics of the genetically encoded Calcium sensor GCaMP3 in AVA and PVC neurons (Tian et al., 2009, Lemieux et al., 2015), while stimulating the PLM cell body expressing Chrimson (Fig. 2A). We first identified the PLM cell body and

**Fig 2:**
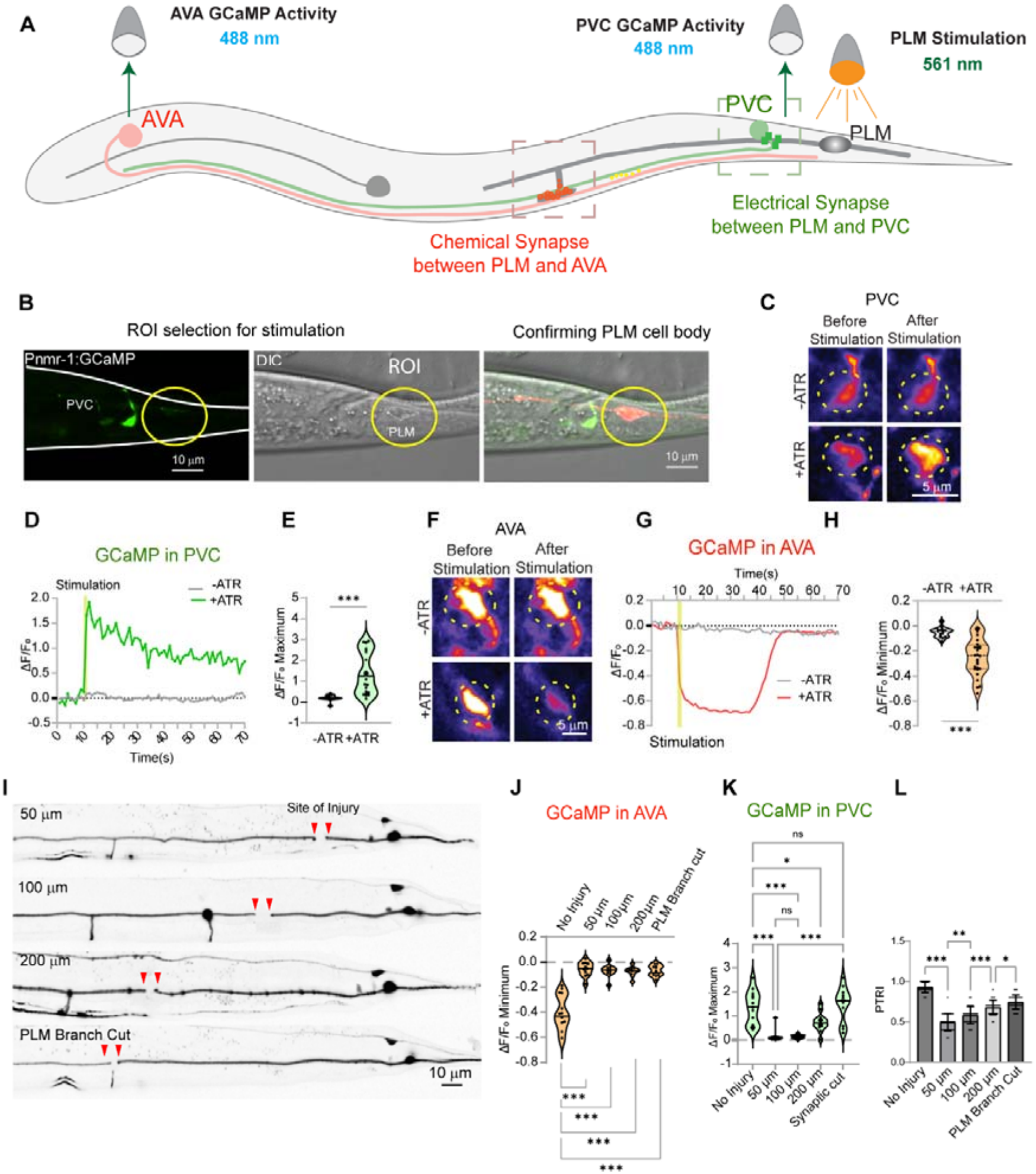
Optogenetic stimulation of PLM neurons inhibits AVA and excites PVC. **A)** Illustration of the optogenetics cum GCaMP imaging. A circular region of interest (20 μm diameter) covering the PLM cell body expressing *shrIS3 [mec-4p*::Chrimson::SL2::mCherry]*; goeIs5 [nmr-1p*::GCaMP3.35] was stimulated for 3 seconds with a 561nm laser, and changes in GCaMP3 fluorescence in AVA and PVC interneurons were acquired using a 488 nm laser. **B)** The PVC and PLM cell bodies were first located by scanning using a 488 nm laser along with DIC. DIC helped locate the PLM cell body as traced by a thin freehand line. The position of the PLM cell body was confirmed after stimulation a experiments complete. **C)** Confocal image of GCaMP3 signal in PVC neurons before and after stimulation of the PLM cell body. Worms grown without ATR are used as a control. **D)** A typical time vs. GCaMP3 fluorescence (ΔF/F_0_) kinetics in PVC is shown. **E)** Violin plot shows the GCaMP3 intensity ratio (ΔF/F_0_ maximum) at a time point when maximum increase in GCaMP3 fluorescence was seen in PVC neuron, N = biological replicates, 3, n = number of worms, 15-23. **F)** Confocal image of GCaMP3 signal in AVA neurons before and after stimulation of the PLM cell body. Worms grown without ATR are used as a control. **G)** A typical time vs. GCaMP3 fluorescence (ΔF/F_0_) kinetics in AVA is shown. **H)** Violin plot shows the GCaMP3 intensity ratio (ΔF/F_0_ minimum) at a time point when maximum decrease in GCaMP3 fluorescence was seen for in AVA. N = 3, n = 15-24). **I)** Confocal images of PLM neurons that were axotomized at different distances from the cell body, including 50 μm, 100 μm, 200 μm, and PLM synaptic branch cut. **J)** Violin plot shows the GCaMP3 intensity ratio (ΔF/F_0_ minimum) at a time point when maximum decrease in GCaMP3 fluorescence was seen for AVA in the axotomized group mentioned in (I). N=3, n=9-12. **K)** Violin plot shows the GCaMP3 intensity ratio (ΔF/F_0_ maximum) at a time point when maximum increase in GCaMP3 fluorescence was seen in PVC neuron in the axotomized group mentioned in (I). N=3, n = 10-11. **L)** Posterior touch response index (PTRI) obtained from the gentle touch assay for control and axotomized worms at different distances from the PLM cell body. N = 3, n = 30. Statistics: For E), H), unpaired t-test; for J), K), L), one-way ANOVA with Tukey’s test. p-value: * <0.05; p-value: ** <0.001; p-value: *** <0.0001.

PVC cell body in the same field of view under a confocal microscope, and made a circular region of interest (ROI) of 20 m diameter encompassing the PLM cell body (Fig. 2A&B).

Stimulating the PLM cell body with a 561nm laser causes an instantaneous increase in GCaMP intensity in PVC by up to 3-fold (Fig. 2C-E, Fig. S2B, Video S2). This change in GCaMP intensity was not observed in worms not treated with all-trans-retinal (ATR) (Fig. 2C-E, Video S2). Similar stimulation of the PLM cell body leads to an instantaneous decrease in GCaMP intensity in the AVA neuron, which was not seen in non-ATR worms (Fig. 2F-H, Fig. S2A, C-D, Video S3). The average decrease in GCaMP intensity was 0.4 times (Figure 2E). This indicates that PLM stimulation inhibits AVA neurons and excites PVC neurons (Fig. 2E, 2F, S2C). Interestingly, when we stimulated the ALM cell body area, we observed increased GCaMP fluorescence in the AVA cell body (Fig. S2E). Thus, ALM stimulation excites AVA neurons, as established previously (He et al., 2026).

To address whether the observed GCaMP response in AVA upon stimulation of the PLM cell body indeed happens through the synaptic branch present at 250 μm away from the cell body we performed axotomy at different distances ranging from 50 μm to the point of the synaptic branch on the anterior neurite of PLM (Fig. 2I). As expected, we observed that the AVA response was perturbed at every injury site (Fig. 2J). Interestingly, the GCaMP response in PVC was unperturbed when the axotomy point was further away from the cell body. However, the same was strongly perturbed when axotomy was performed near the cell body (Fig. 2K). This was consistent with the trend of reduced posterior gentle touch responses at varying axotomy positions on PLM (Fig. 2L). The reduction in touch response was inversely related to the distance between the soma and the axotomy site (Fig. 2L). Thus, we conclude that PLM stimulation inhibits AVA and excites PVC. When the PLM axon is injured closer to the cell body, the GCaMP response is perturbed in both AVA and PVC.

### Glutamate-gated chloride channel AVR-14 confers the inhibitory nature of the chemical synapse without influencing the excitatory property of the electrical synapse

Next, we wanted to figure out how the PLM neuron inhibits the AVA neuron through the chemical synapse in our optogenetics assay (Fig. 3A). PLM is a glutamatergic neuron (Lee et al., 1999), and forms a chemical synapse with the AVA in the ventral nerve cord (White et al., 1986). Based on this, we hypothesised that glutamate-gated chloride channels in AVA neurons might inhibit AVA excitability upon glutamate release from PLM during communication between PLM and AVA. According to the single-cell sequencing atlas (Taylor et al., 2021), we learnt that two transcripts, namely *avr-14* and *glc-4,* are expressed in AVA (Fig. 3B), which encode glutamate-gated chloride channels (Cully et al., 1994, Cully et al., 1996, Gat et al., 2023, He et al., 2026, Vassilatis et al., 1997). When we imaged GCaMP dynamics in AVA while stimulating PLM in the *avr-14* mutant, we saw a strong and significant reduction in ΔF/F_0_minimum (Fig. 3C-E, Video S4). In the *glc-4* mutant as well, there is a reduction in ΔF/F_0_minimum value; however, the extent of reduction in the *glc-4* mutant was milder (Fig. 3E). Expression of the wild-type copy of *avr-14* in AVA neuron using the *flp-18* promoter in the *avr-14* mutant rescued the ΔF/F_0_minimum value significantly

**Fig. 3:**
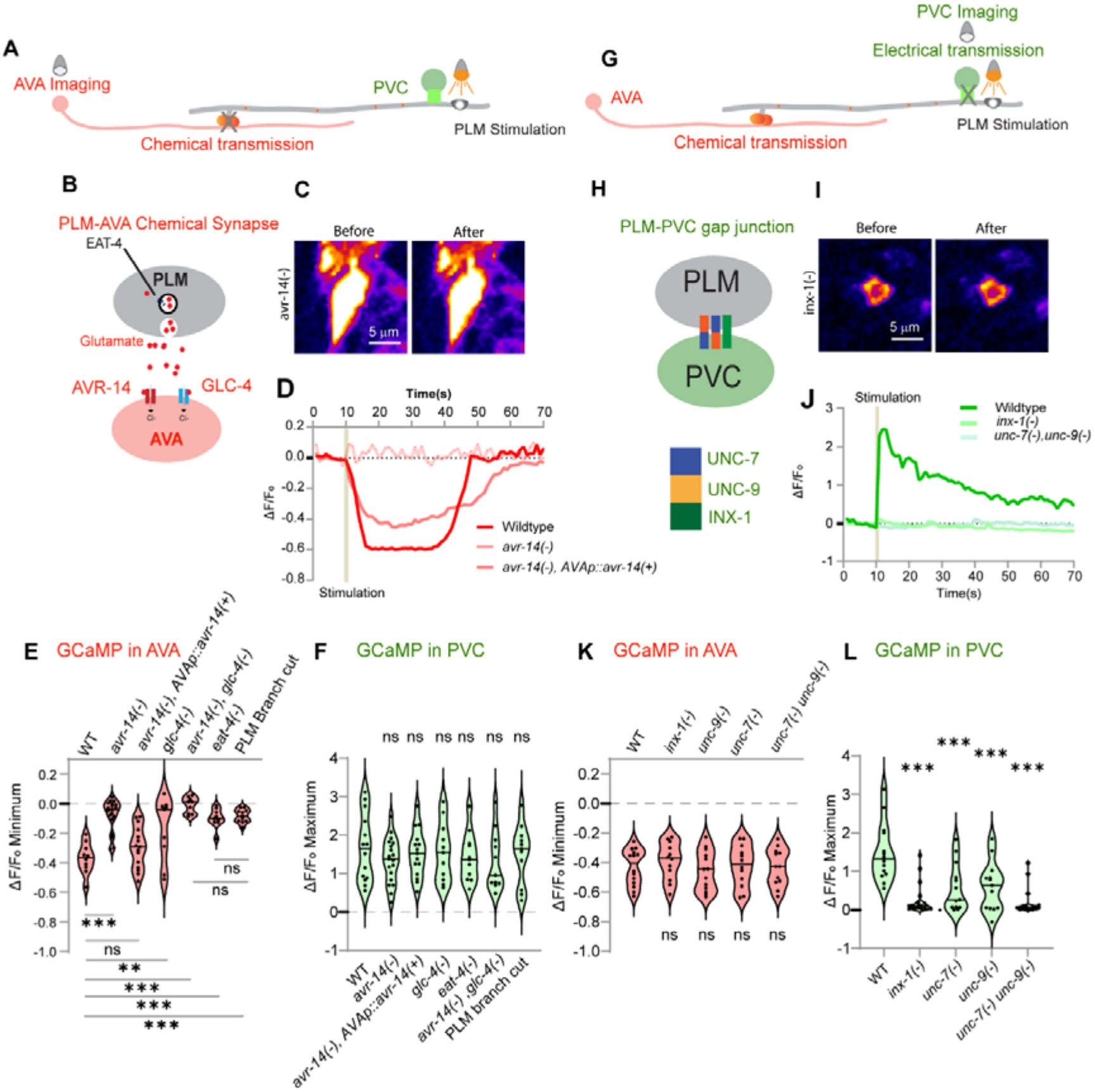
The molecular components of the inhibitory chemical connection and excitatory electrical connection in PLM neurons. **A)** Illustration for using mutants affecting the components of the chemical synapse between PLM and AVA in the optogenetics cum imaging experiment. **B)** Expression patterns of the glutamate-packaging machinery EAT-4 and Glutamate-gated chloride channels AVR-14 and GLC-4 in presynaptic (PLM) and postsynaptic (AVA) neurons. **C)** Confocal images of GcaMP3 signal in the AVA neuron before and after stimulation in *avr-14(ad1302*). The experiment is done in *shrIS3* [*mec-4p*::Chrimson: SL2:mCherry]*; goeIs5* [*nmr-1p*::GCaMP3.35] background. **D)** A typical time vs. GCaMP fluorescence (ΔF/F_0_) kinetics in AVA shown for wild type*, avr-14(ad1302),* and *[ avr-14(ad1302); etyEx140* [*flp-18p*::*avr-14*(cDNA-first6exons)::*avr-14*(gDNA from exon6 to end]]. **E)** Violin plot shows the GCaMP3 intensity ratio (ΔF/F_0_ minimum) at a time point when maximum decrease in GCaMP fluorescence was seen for in AVA for Wildtype*, avr-14(ad1302),* NBR963*(avr-14(ad1302), etyEx140), eat-4(ky5), glc-4(ok212),* double mutant of *avr-14(ad1302), glc-4(ok212)* and PLM Synaptic branch cut of PLM neuron with ΔF/F_0_ minimum graph for AVA neuron. N = biological replicates, 3, n = number of worms, 9-19. **F)** The violin plot shows the ΔF/F_0_ maximum of GcaMP3 intensity for PVC neuron in the genetic background mentioned in (E), N = 3, n = 9-19. **G)** Illustration for using mutants affecting the components of the electrical synapse between PLM and PVC in the optogenetics cum imaging experiment. **H)** Illustration of the hemichannel subunits at the Gap junction between PLM and PVC electrical synapse. INX-1 forms a homomeric bridge between PLM and PVC. Whereas UNC-9 and UNC-7 form a heteromeric bridge between PLM and PVC. **I)** Confocal images of GcaMP3 signal in the AVA neuron before and after stimulation in *inx-1(amz11)*. **J)** A typical time vs. GcaMP3 fluorescence (ΔF/F_0_) kinetics in AVA shown for *wild-type, inx-1(amz11), and unc-9(fc16) unc-7(e5)* double mutant backgrounds. **K)** Violin plot shows the GCaMP3 intensity ratio (ΔF/F_0_ minimum) at a time point when maximum decrease in GCaMP3 fluorescence was seen for in AVA in *inx-1(amz11), unc-9(e101), unc-7(e5),* and *unc-9(fc16) unc-7(e5)* double mutant backgrounds. N=3, n= 12-14. **L)** Violin plot shows the GCaMP intensity ratio (ΔF/F_0_ maximum) at a time point when maximum increase in GCaMP fluorescence was seen in PVC neuron in the genetic background mentioned in (K). N=3, n=12-14. Statistics: One-way ANOVA with Tukey’s test, p-value: * <0.05; p-value: ** <0.001; p-value: *** <0.0001.

(Fig. 3D-E, Fig. S3 A-C), indicating an AVA-specific role for AVR-14 as an inhibitory glutamate-gated channel (Fig. 3B). Since the L-glutamate transmembrane transporter EAT-4 is involved in releasing glutamate from PLM neurons (Lee et al., 1999, Rankin and Wicks, 2000), we tested the *eat-4* loss of function mutant for the GCaMP dynamics in AVA in response to PLM stimulation. Consistently, ΔF/F_0_ minimum value was significantly increased in the *eat-4* mutant, like the loss-of-function *avr-14* mutant (Fig. 3E). This result also indicates the role of glutamatergic synaptic transmission between PLM and AVA neurons driving AVA inhibition. However, the GCaMP response in the PVC neuron to optogenetic stimulation of the PLM soma remains unchanged in the *avr-14*, *glc-4,* and *eat-4* mutants (Fig. 3F). This indicates that neurotransmission through the electrical synapse between PLM and PVC is independent of chemical synapse function.

We also wanted to test the role of the hemichannel gap-junction components that are shown to function at the electrical synapse between PLM and PVC (White et al., 1986) for the touch sensory function (Bhattacharya et al., 2019, Vats et al., 2026) in the GCaMP dynamics in PVC in PLM-stimulated conditions (Fig. 3G-H). These proteins are expressed in both PLM and PVC, and the INX-1 subunit plays a pivotal role in forming the functional complex of INX-1, UNC-7, and UNC-9 (Taylor et al., 2021, Bhattacharya et al., 2019). We saw a significant drop in F/F_0_ maximum value for GCaMP dynamics in the PVC neuron during the stimulation of PLM in the *inx-1* mutant (Fig. 3I-K, Fig. S3 D-F, Video S5). Although *unc-7* and *unc-9* mutants individually showed a mild drop in ΔF/F0 maximum value in PVC, the *unc-7; unc-9* double mutant severely impacts the GCaMP response in PVC (Fig. 3L). However, the GCaMP response in AVA remains unaffected in each of the *inx-1, unc-7*, and *unc-9* mutants (Fig. 3K).

Overall, this analysis suggests that the electrical and chemical synapses in PLM can function independently to excite PVC and inhibit AVA, respectively.

### The chemical and electrical synapses perform two distinct functions for seamless reversal of backwards-moving worms upon posterior touch stimulus

Next, we wanted to understand how these two physiologically decoupled synapses contribute to the PLM’s touch-sensory function. The gentle-touch assay with an eyelash is a standardised behavioural method for assessing the function of the gentle-touch neuronal circuit (Chalfie et al., 2014, Basu et al., 2017, Basu et al., 2021, Chalfie and Sulston, 1981). PLM neurons mediate the posterior body touch response (Basu et al., 2017). A few previous studies have shown that the electrical synapse between PLM and PVC is the major driver of the posterior gentle touch response using the eyelash assay (Vats et al., 2026, Chalfie et al., 1985). The role of the chemical synapse between the PLM and AVA in posterior touch response remains elusive. We alternately touched the anterior and posterior parts of the worm with an eyelash and found that both anterior and posterior touch responses are mildly affected in mutants for glutamate-gated chloride channels, as well as in the *eat-4* mutant that compromises glutamate release from PLM (Fig. 4A, S4A). Only in the *eat-4* or *avr-14; glc-4* backgrounds, the reduction in touch response was significant (Fig. 4A, Fig. S4A). The removal of the synaptic branch of PLM also reduced the PTRI to the same extent as *avr-14; glc-4* background, indicating again that blocking the glutamate-gated transmission between PLM and AVA is equivalent to physically removing the synaptic branch (Fig. 4A).

**Fig 4:**
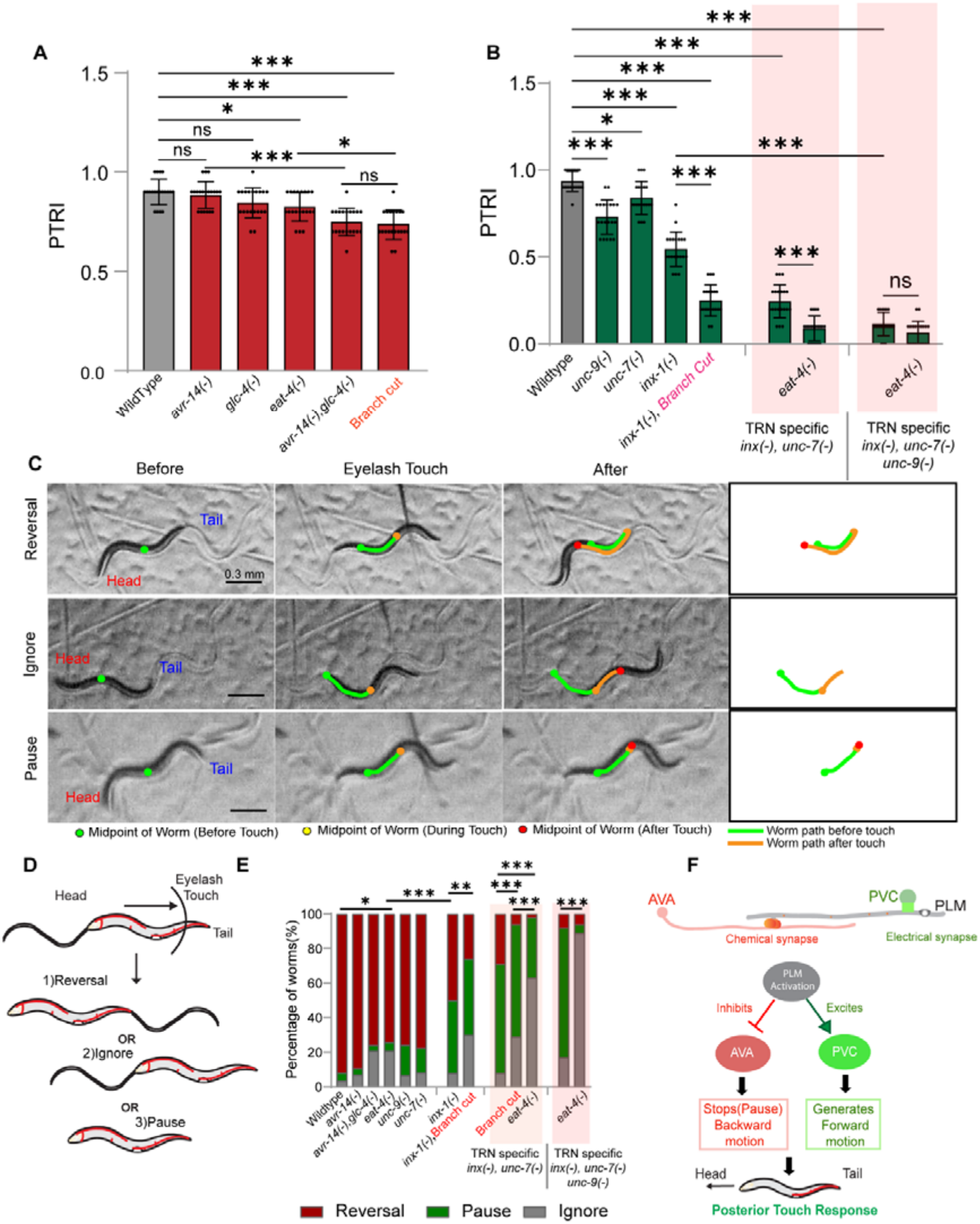
The chemical and electrical synapses in PLM perform distinct functions in response to posterior eyelash touch to a backwards-moving worm. **A)** Bar Graph presents posterior touch response index (PTRI) from gentle touch assay with *avr-14(ad1302), glc-4(ok212), eat-4(ky5), avr-14(ad1302) glc-4(ok212)* double mutant. Branch cut is defined as laser injury on the PLM neurite forming a synapse in the ventral nerve cord. N = Biological replicates, 3, n = number of worms, 20). **B)** Bar graph present PTRI from Gentle touch assay with gap junctions mutants as *unc-9(e101), unc-7(e5),inx-1(amz11),* PLM branch cut in *inx-1(amz11),* PLM specific *inx-1* and *unc-7* double mutant *(amz60* [FRT3::*unc7*::FRT3])*, amz18*[FRT::inx1a::FRT]*, amxEx111[mec4p*::FLP, *mec4p*:GFP]), PLM specific *inx-1* and *unc-7* double mutant in *eat-4(ky5)* background, PLM specific *inx-1, unc-9* and *unc-7* triple mutant *( (unc-7(amz60*[FRT3::*unc-7*::FRT3]*), inx-1(amz18*[FRT::*inx-1*::FRT]*); unc-9(amz32*[FRT::*unc-9*::FRT*]), amzIs18*[mec-4p::Flp::t2a::eBFP, mec-4p::eGFP]), PLM specific *inx-1, unc-9* and *unc-7* triple mutant in *eat-4(ky5)* background. N = 3, n = 20. **C)** Montage of time frames and reconstructed paths before, during, and after applying the eyelash touch. **D)** Illustration of the behaviour following the application of the posterior eyelash touch to a backwards-moving worm. ‘Reversal’ is denoted when backward-moving worm reverses to forward direction after the eyelash touch. ‘Pause’ is scored when backwards-moving worm stops moving backwards after the eyelash touch. Likewise, ‘Ignore’ is scored when backwards-moving worm ignores the eyelash touch and keeps moving in the same direction. **E)** Bar graph presents percentage of worms showing the different behaviours following the application of the posterior eyelash touch to a backwards-moving worms as described in (D). N = 3, n = 30. Strains used are mentioned in A) and B). **F)** Mode of operation of the chemical and electrical synapses in the PLM neuron. A backwards-moving worm, in response to a posterior eyelash stimulus stops moving backwards due to the action of the PLM-AVA chemical synapse, while the electrical activity between PLM and PVC drives the forward movement. Statistics: For A), B): one-way ANOVA with Tukey’s test; E): chi-square test. p-value: * <0.05; p-value: ** <0.001; p-value: *** <0.0001.

Whereas, in the mutants for gap-junction subunits, the posterior touch response was robustly perturbed (Fig. 4B,). Especially in the *inx-1* mutant, the response was reduced by 50%, the PTRI was further reduced when both *inx-1* and *unc-7* were deleted specifically in PLM by expressing CRE recombinase in TRNs (Fig. 4B). When the synaptic branch was removed by laser surgery in the *inx-1* mutant, the PTRI dropped significantly compared to *inx-1* mutant alone (Fig. 4B). This indicated that perhaps the chemical synapse and the electrical synapse play an additive role in the posterior touch response behaviour. In the case of the anterior touch response, except in the *inx-1(-), unc-7(-)* double mutant, the rest showed a mild effect on the behaviour. (Fig. S4B)

While doing the touch response assay, in gap-junction mutants, we often saw that when a backwards-moving worm does not respond to posterior touch, either it keeps moving backwards completely ignoring the eyelash touch (‘ignore’ class), or it pauses when touch is applied although does not reverse the movement (‘pause’ class) (Fig 4C, Video S6). In *inx-1* mutant, about 40% of responses belong to the ‘pause’ class, and in the *inx-1; unc-7* double, about 55% of responses were of the ‘pause’ class (Fig. 4D). We postulated that when posterior touch is applied to a loss of function hemichannel mutant that is moving backward, the chemical synapse of PLM would inhibit the AVA neuron, which is connected to the motor neurons for backward movement (White et al., 1986, Chalfie et al., 1985). As a result, mutant worms lacking gap-junction channels would stop backward movement when touched. To test this hypothesis, we did the same assay in *inx-1; unc-7; eat-4* triple mutant and *inx-1; unc-9; unc-7; eat-4* quadruple mutant. We indeed found that the ‘ignore’ response is increased significantly and ‘pause’ response is decreased proportionally in these genetic backgrounds as compared to the respective double and triple mutant background (Fig. 4E). Similarly, a synaptic cut through laser injury in the *inx-1* mutant also showed enhanced ‘ignore’ behaviour (Fig. 4E). These data suggest the PLM-AVA synapse acts as a brake on the motor neuron for backward movement, whereas the PLM-PVC synapse acts as an accelerator for controlling the motor neuron for forward locomotion, improving coordination during the touch response (Fig. 4F).

### Communication between PLM and its postsynaptic neurons through electrical and chemical synapses is restored following successful axon regeneration

Next, we asked how much plasticity these decoupled synapses possess in adulthood in the face of neuronal injury or progressive aging. Previous studies suggest that PLM anterior neurites can regrow following laser axotomy, eventually restoring posterior touch sensation (Basu et al., 2017, Abay et al., 2017, Basu et al., 2021). In particular, two distinct patterns of axon regrowth events strongly correlate with touch function restoration in the eyelash assay. About 30 to 40% of injured axons make growth cones and re-join the distal part through a well-characterised cell fusion-based mechanism, repairing the entire neuron (Ghosh-Roy et al., 2010, Neumann et al., 2015, Neumann et al., 2011), (Fig. 5A). This was termed ‘self-fusion’ (Ghosh-Roy et al 2010), which was highly correlated with rapid regain of posterior touch response (Basu et al., 2017, Abay et al., 2017). Another fraction of the regenerating axon often gets targeted towards the ventral nerve cord and fasciculates along the cord, also leading to functional recovery (Basu et al., 2021), (Fig. 5A). The remaining “Other” regeneration patterns involving ‘dorsal Targeting’, ‘multiple branching’, or ‘straight regrowth’ never correlated with behavioural recovery (Fig S5 A&B) (Basu et al., 2021).

**Fig. 5:**
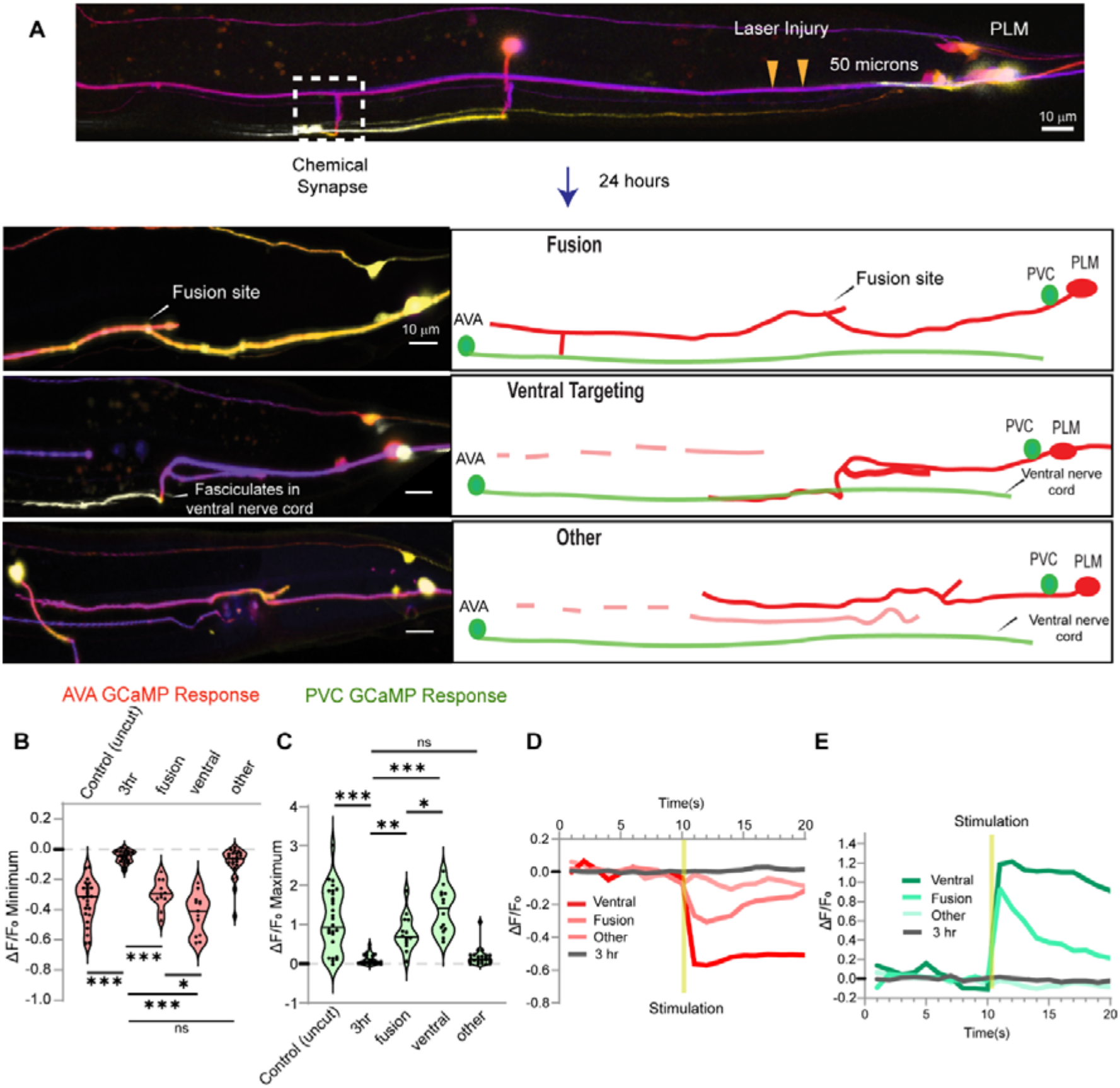
**Synaptic connectivity of PLM neuron with AVA and PVC re-established through neurite regeneration in case of Fusion and Ventral targeting events**. **A)** The pseudo-coloured for depth-coded z-stack confocal images along with the illustrations of PLM axon injury site and various types of regeneration patterns after 24 hours: Fusion, Ventral targeting, and Other regeneration patterns (which includes straight, multiple, and dorsal) in worm expressing *shrIs3* [*mec-4p*::Chrimson: SL2:mCherry]; *goeIs5* [*nmr-1p*::GCaMP3.35] . **B)** Violin plot shows the GCaMP3 intensity ratio (ΔF/F_0_ minimum) at a time point when maximum decrease in GCaMP3 fluorescence was seen in AVA for uncut, 3 hours after injury, and at 24 hours after injury in different types of regeneration patterns. N = Biological replicates, 3, n = number of worms, 14-30. **C)** Violin plot shows the GCaMP3 intensity ratio (ΔF/F_0_ maximum) at a time point when maximum increase in GCaMP3 fluorescence was seen in PVC neuron for the conditions mentioned in (B). N=3, n= 11-25. **D)** A typical time vs. GCaMP3 fluorescence (ΔF/F_0_) kinetics in AVA shown for 3 hours after laser injury(grey), and after 24 hours of injury in different types of regeneration patterns like Fusion(red), Ventral targeting (dark red), and others (light red). **E)** A typical time vs. GCaMP3 fluorescence (ΔF/F_0_) kinetics in PVC shown for 3 hours after laser injury(grey), and after 24 hours of injury in different types of regeneration patterns like Fusion(green), Ventral targeting (dark green), and others (light green). Statistics: One-way ANOVA with Tukey’s test; p-value: * <0.05; p-value: ** <0.001; p-value: *** <0.0001

We hypothesised that, in “fusion” events, successful restoration of posterior touch response might occur through optimal remodelling of electrical and chemical synapses. In contrast, in ‘ventral targeting’ events, touch function might be recovered through ectopic formation of a chemical synapse between PLM and AVA in the ventral nerve cord, which was indicated by the enrichment of the presynaptic reporter RAB-3: GFP along the ventral nerve cord (Basu et al., 2021). We systematically measured GCaMP dynamics in AVA and PVC while stimulating the PLM cell body at various time points before and after PLM axotomy (Fig. 5B&C, Fig. S5 C-J). We observed that for both ‘fusion’ and ‘ventral targeting’ events, the ΔF/F0 maximum in the PVC neuron increased significantly compared with the value obtained at 3 hours post-axotomy (Fig. 5C&E, Fig. S5 G-J). However, the value for the ‘ventral targeting’ events was higher than that corresponding to the ‘fusion’ events (Fig. 5C-E). In contrast, the value for the ‘other events’ class (Fig. S5A) did not increase from the value at 3 hours post-axotomy (Fig. 5C-D). This indicated that both ‘fusion’ and ‘ventral targeting’ during PLM axon regeneration restored electrical communication between PLM and PVC. However, ‘ventral targeting’ events led to better repair of the electrical synapse.

A similar analysis for AVA neurons also showed that inhibitory chemical communication between PLM and AVA is restored in both ‘fusion’ and ‘ventral targeting’ events (Fig. 5B&D, Fig. S5 C-F)). Interestingly, again, the F/F0 minimum value was significantly lower for the ‘ventral targeting events’ than for the ‘fusion’ events, indicating that ‘ventral targeting’ leads to hyperactivity in both the electrical and chemical synapses (Fig. 5E-F).

### Glutamate-gated neurotransmission through PLM and AVA neurons plays an important role in the remodelling of the electrical synapses between PLM and PVC during axon regeneration

Next, we wanted to understand how components of gap-junction channels and inhibitory chemical synapses are engaged in rebuilding these functional synapses during axon regeneration. In particular, we used the *inx-1* and *avr-14* mutants, which significantly abrogate electrical and chemical activity, as discussed in previous sections. Total regrowth, fusion frequency, and ventral targeting events are unaffected in these two mutants (Fig. S6A-C), confirming that these proteins are not essential for regeneration events. The neural activity correlates of PLM-AVA communication upon PLM stimulation, as represented by The ΔF/F_0_ minimum value, did not change at 24 hours post-injury compared to 3 hours in the

*avr-14* mutant. This was not surprising, as the *avr-14* mutant had diminished chemical communication even before injury (Fig. 6B-C and Fig. S6H &M). The ΔF/F_0_ minimum value for the AVA neuron corresponding to both fusion and VT events in the *inx-1* mutant was comparable to the wild-type background at 24 hours post-injury (Fig. 6B-C, Fig. S6N), indicating that PLM-AVA communication in the successful regeneration events is restored independent of electrical synapse activity.

**Fig. 6:**
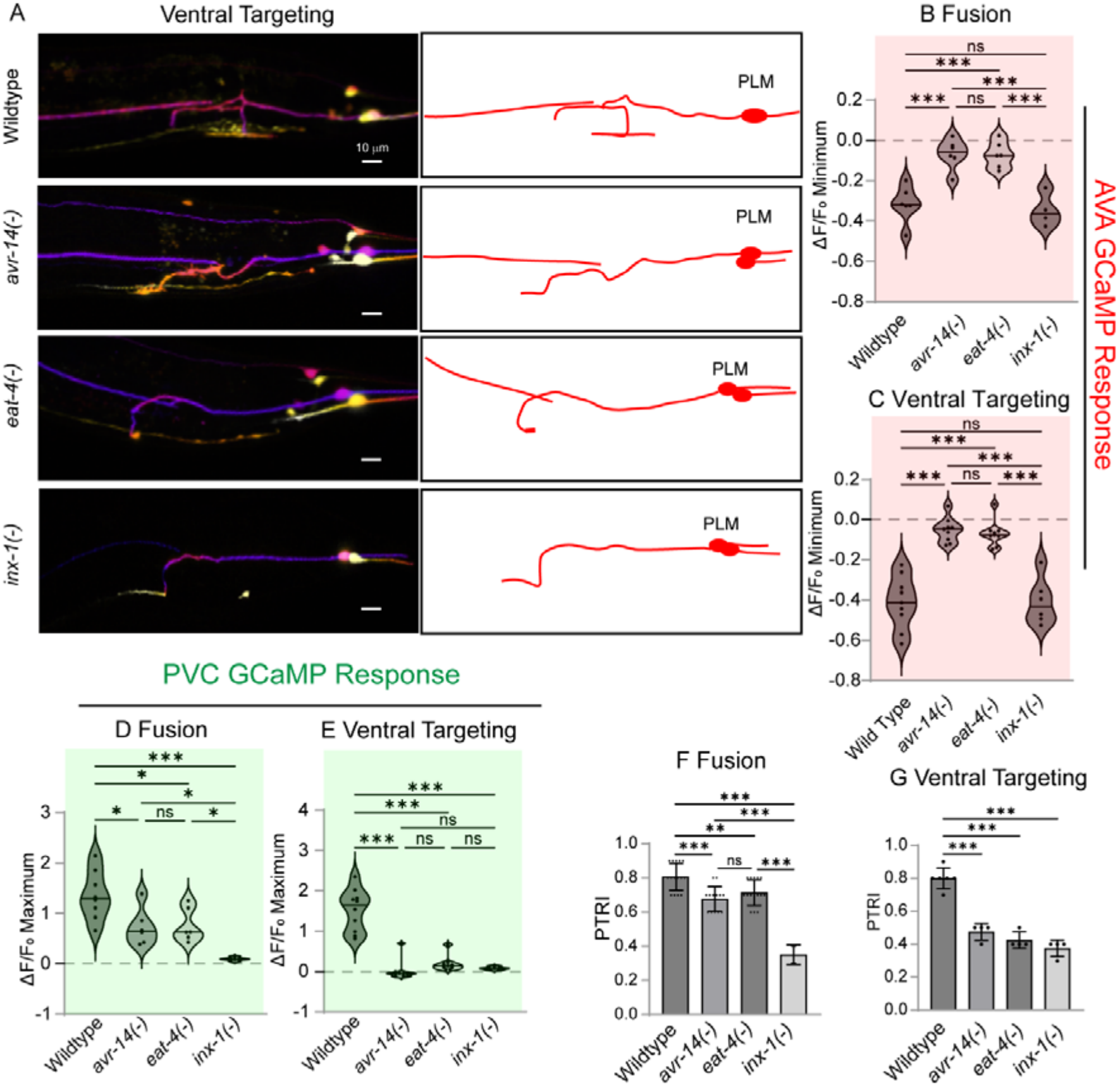
Glutamate-gated neurotransmission through PLM and AVA is necessary for successful recovery in electrical communication between PLM and PVC. **A)** The pseudo-colored depth-coded z-stacked representative confocal images along with illustration of Ventral targeting events of wild-type, *avr-14(ad1302), eat-4(ky5), inx-1(amz11)* in *shrIs3* [*mec-4p*::Chrimson: SL2:mCherry]; *goeIs5* [*nmr-1p*::GCaMP3.35] background **. B)** Violin plot shows the GCaMP3 intensity ratio (ΔF/F_0_ minimum) at a time point when maximum decrease in GCaMP3 fluorescence was seen for in AVA in case of fusion events for the worms describe in (A). N = biological replicates, 3, n = number of worms, 4-8, **C)** Violin plot shows the GCaMP3 intensity ratio (ΔF/F_0_ minimum) at a time point when maximum decrease in GCaM3P fluorescence was seen for in AVA in case of ventral targeting events for the worms described in (A). N = 3, n = 5-9**. D)** Violin plot shows the GCaMP intensity ratio (ΔF/F_0_ maximum) at a time point when maximum increase in GCaMP3 fluorescence was seen in PVC neuron in case of fusion events for the worms described in (A). N = 3, n = 4-8**. E)** Violin plot shows the GCaMP3 intensity ratio (ΔF/F_0_ maximum) at a time point when maximum increase in GCaMP3 fluorescence was seen in PVC neuron in case of ventral targeting events for the worms describe in (A). N=3, n=5-10. **F) & G)** The Bar graph present PTRIs value from gentle touch assay in wildtype, *avr-14(ad1302), eat-4(ky5), inx-1(amz11)* mutants in case of fusion. N=3, n=4-15, and Ventral targeting events N=3, n=4-6. The PLM was labelled with GFP in this mutant for laser injury and regenerated neurite imaging (*muIs32* [*mec7p::GFP*] For *avr-14(-) & eat-4(-)*) and *zdIs5*[*mec-4p::GFP*] in case of *inx-1(-))* to image the PLM neurite. Statistics: One-way ANOVA with Tukey’s test, p-value: * <0.05; p-value: ** <0.001; p-value: *** <0.0001.

However, the neural correlate of PLM-PVC communication upon PLM stimulation at 24 hours post-injury was significantly reduced in the *avr-14* mutant compared to the wild-type control. This was the case for both ‘fusion’ and ‘ventral targeting’ events (Fig. 6D-E, and Fig. S6I). In particular, the ΔF/F_0_ maximum value in the *avr-14* mutant corresponding to the ‘Ventral Targeting’ at 24 h remained unchanged from the 3 h value (Fig. S6I)). Also, ΔF/F_0_ maximum value in the *avr-14* mutant corresponding to the ‘Fusion class’ at 24 h was significantly lower compared to the wild-type control (Fig. S6H &I). A similar pattern is also seen in *eat-4* mutants (Fig. 6C&E, S6K&O). ΔF/F_0_ maximum value in the *inx-1* mutant was significantly low in uncut condition and that remains the same after injury and different regeneration patterns as well as in behaviour (Fig S6G&J). This phenomenon is also reflected in behaviour in the *avr-14* and *eat-4* mutants. In the case of ventral targeting events, the behavioural recovery is not seen in mutants affecting chemical synapses (Fig. 6F-G, S6D-F). This indicates that recovery in electrical synapse activity between PLM and PVC depends on a functional chemical synapse.

### Components of both chemical and electrical synapses are localized at the ectopic location along the ventral nerve cord during axon regeneration

Because components of the inhibitory synapse play a driving role in remodelling both chemical and electrical synapses during axon regeneration, we asked whether PLM axotomy would remodel the physical locations of electrical and chemical synapses. We used a fluorescent reporter of EAT-4, EAT-4::pHluorin (Cheng et al., 2022), to image the TRN before and after axotomy. Usually, at the end of the synaptic branch, there was an enrichment of EAT-4::pHluorin along the ventral cord (arrowheads, Fig. 7A). The EAT-4::pH was present in puncta-like structures aligned along the ventral nerve cord (arrowheads, Fig. 7A). In case of ventral targeting events, the regenerated PLM axon usually fasciculate along the ventral cord after reaching the cord area (Fig. 7A, Fig S7 A), (Basu et al., 2021). We saw a similar puncta-like pattern for EAT-4::pH reporter aligned along the regenerated axon along the cord in case of ‘ventral targeting’ events (arrowheads, Fig. 7A). To measure the EAT-4 accumulation along the ventral cord, we have measured the EAT-4::pH intensity with respect to diffusible reporter mCherry, and found the before injury, EAT-4::pH level is significantly higher in the region of interest (ROI) along the ventral nerve cord (VNC ROI) as compared to the ROI placed along the anterior neurite of PLM (Ant ROI) (Fig. 7B). The enrichment ratio ventral targeting’ event. “Ant ROI” denotes a 20 μm line-ROI on the anterior neurite at 20 μm from the cell body, while the “VNC ROI” and “Non-VNC ROI” denote the 20 μm ROI placed either along the ventral nerve cord or other regenerating neurites that regrow in any direction, except the ventral nerve cord. for the quantitative measurement of EAT-pH and mCherry intensities. **B)** Violin plot shows the EAT-4::pHluorin intensity normalized to the mCherry intensity in various regions of interest (ROIs) on the PLM neuron as, mentioned in (A). N= biological replicates, 3, n = number of worms, 8-13. **C)** Confocal images and illustrations showing the localization of endogenously tagged INX-1 in PLM neurite in the CRISPR-engineered strain *amz01* [*inx-1a*:: tagRFP]; *zdIs5* [*mec-4p*::GFP] before and after axon injury. Two prominent puncta of INX-1::Tag::RFP are seen on the anterior neurite near the cell body region (arrowheads). Few new puncta of INX::RFP appear along the ventral nerve cord in ‘ventral targeting’ event (arrowheads))at 48 hours post-injury. “Ant ROI” denotes a 20 μm line-ROI on the anterior neurite encompassing the Gap-junction between PLM and PVC near PLM soma, while the “dist ROI” denote the 20 m ROI placed along the anterior neurite at 80-100 μm from PLM soma and “VNC ROI” denote the 20 μm ROI placed along the ventral nerve cord in the ‘ventral targeting’ event to measure the intensity of INX-1::RFP and GFP. **D)** Violin plot of the number of INX-1::tagRFP puncta near the cell body in cases of pre-injured, 3 hrs. after injury, uninjured and types of regeneration patterns after 48 hours. N=5, n=4-12. **E)** Violin plot of peak Intensity measurement from the ratio of INX-1::RFP puncta normalized to the GFP intensity near the Cell body in cases of Pre-injured, 3 hours after injury, and types of regeneration patterns after 48 hours. N=5, n=12-20. **F)** Violin plot of mean intensity from the ratio of INX-1::tagRFP normalized to the GFP intensity at the ventral nerve cord (in cases of Non-ventral targeting events regenerating neurites), anterior neurite, and near the cell body in cases of Pre-injury, 3 hours after injury, and regeneration events. ROI marked in C) N=3, n = 6 Statistics: One-way ANOVA and Tukey’s multiple comparison test were used for Fig. 7E, F. Also, an F test was used to compare variance for Fig. 7D. p-value: * <0.05; p-value: ** <0.001; p-value: *** <0.0001 is comparable in the VNC ROI in case of ventral targeting event (Fig. 7D). This ratio in the other branches such as dorsal (Fig. 7A) or other random branches (termed as non-ventral in Fig. 7B) remained very low and comparable to the value obtained in the anterior neurite of PLM, indicating the enrichment only occurs along the cord in case of ventral targeting events (Fig. 7A&B).

**Fig. 7:**
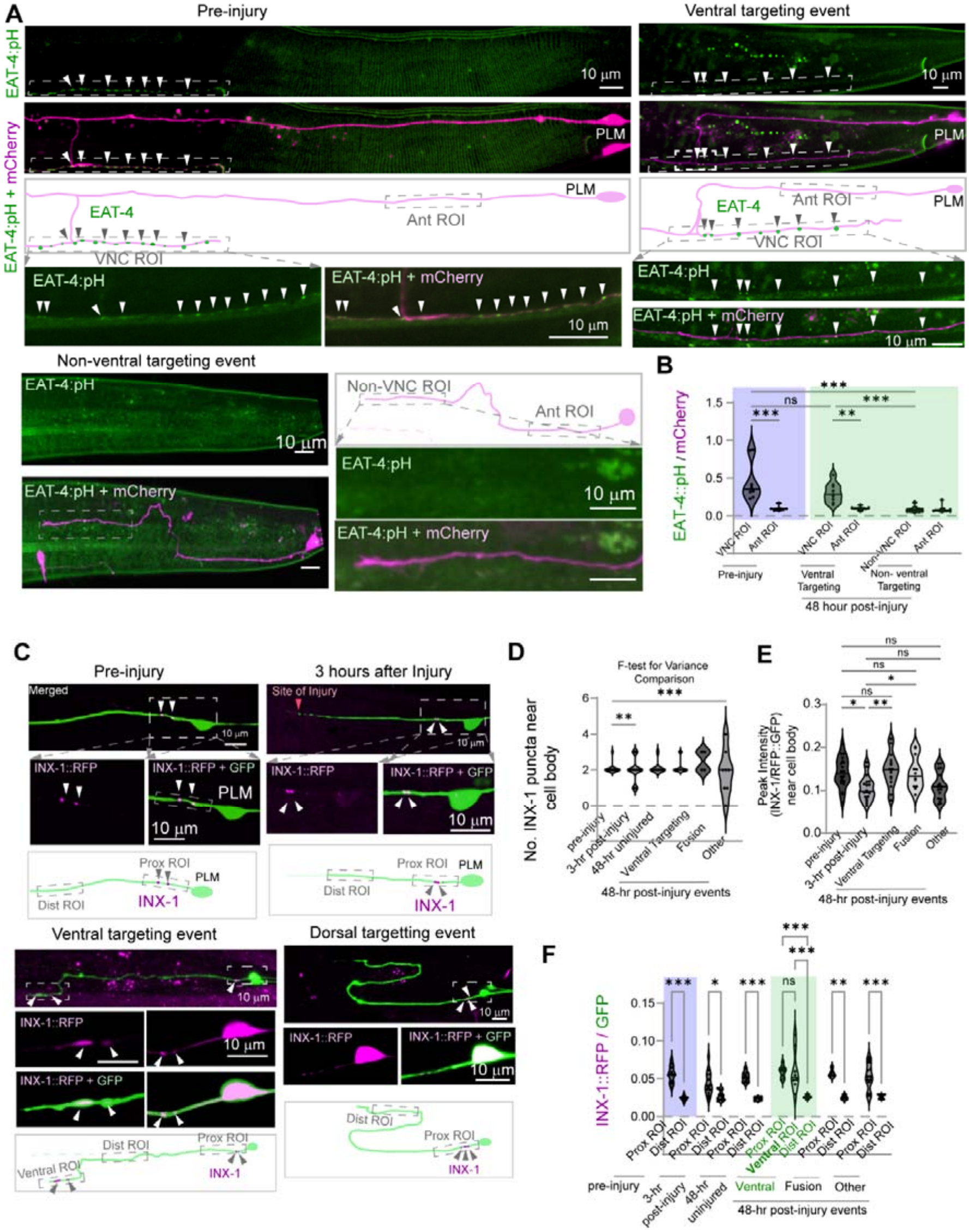
Remodeling of EAT-4 and INX-1 localization during axon regeneration. **A)** Representative images and illustration of EAT-4::pHluorin (EAT-4::pH) localization from the confocal scan done in the genetic background of *tbIs433* [*mec-4p*::*eat-4*::pHluorin + *myo-2p*::mCherry]. The PLM neuron was tagged with mCherry (*shrIs3* [*mec-4p*::Chrimson:SL2: :mCherry]. The white arrowheads show EAT-4::pHluorin puncta along the ventral nerve cord in ‘developmental synapse’ and ‘ventral targeting’ events. Zoomed images of the ventral nerve cord area (dotted boxes) show developmental synapses and ectopic synapses during

We also looked at the localization pattern of hemichannel subunit INX-1::RFP, which showed two prominent spots near the cell body along the anterior neurite (arrowheads, Fig. 7C) as reported before (Vats et al., 2026). After axotomy at 50 um from the cell body, the INX-1::RFP reporter became more variable in puncta number (Fig. 7D); puncta intensity (Fig 7E) and the distance between puncta also decreased significantly following axon injury (Fig. S7C). This correlated with the perturbation of PLM-PVC electrical activity that we detected due to axotomy near the cell body. Variability in puncta number and intensity is significantly restored in the ‘fusion’ and ‘ventral-targeting’ categories (Fig. 7D-E). Interestingly, in ventral-targeting events, new INX-1::RFP puncta appeared along the ventral nerve cord (arrowhead, Fig. 7C), where EAT-4 is also enriched (arrowheads, Fig. 7A). We measured the intensity of the INX-1::RFP reporter in various regions of interest (ROIs) in PLM, such as the location of the PLM-PVC gap junction near the cell body, called the proximal ROI, and ROI in distal locations (Fig. 7C&F, Fig S7B). INX-1::RFP intensity is significantly higher in the proximal ROI than in the distal ROI (Fig. 7F). We also measured INX-1::RFP intensity in various axon regeneration events (Fig. 7C, F). The INX-RFP intensity value along the ventral nerve cord (ventral ROI) was significantly higher than in any other region (Fig. 7C, F), and the value was comparable to the value in the proximal ROI, where the PLM-PVC gap junction is physically located (Fig. 7F). This indicated the appearance of a new gap-junction-like structure in the area of the new chemical synapse formed during fasciculation of the regenerated axon along the cord.

We also analysed the localization of the presynaptic marker RAB-3::mCherry in Wildtype as well as in the *avr-14(-)* mutant. We observed that in developmental synapses, the localization of RAB-3 in *avr-14(-)* mutant was similar to wildtype (Fig S7D&E), but in the case of the ventral targeting event, RAB-3 localization was lower compared to wildtype (Fig S7D&F)

## Discussion

The PLM neuron mediates posterior gentle touch sensation by generating motor output through its connections with interneurons (Chalfie et al., 1985, Chalfie et al., 2014, Wicks and Rankin, 1995). The electrical synapse involving hemichannels between PLM and PVC generates a forward response when a backwards-moving worm is touched at the posterior body (Vats et al., 2026, Bhattacharya et al., 2019). The role and nature of the chemical synapse that PLM forms with AVA via the ventral synaptic branch (Chalfie et al., 1985, White et al., 1986) remain speculative. By combining optogenetics and GCaMP imaging, we found that PLM inhibits AVA and that removing the branch via neurosurgery perturbs PLM’s inhibitory effect on AVA. Moreover, we found that both the glutamate-gated chloride channel AVR-14 in AVA and the glutamate transporter EAT-4, which packages glutamate in PLM neurons (Lee et al., 1999), mediate this inhibition. We have also shown that this inhibitory chemical synapse between PLM and AVA pauses the backwards movement of worms in response to posterior touch stimuli (Fig. 4F, Fig. 8A). In this framework, the chemical and electrical synapses play distinct, independent roles in touch sensation (Fig. 4F, Fig. 8A). This is also supported by the observation that electrical activity between PLM and PVC remains unaffected even when the chemical synapse between PLM and AVA is compromised in early life stages. This contrasts with observations in the anterior touch circuit involving ALM and AVM (He et al., 2026). In the absence of functional chemical synapses in ALM/AVM, gap junction development was severely compromised (He et al., 2026). This may reflect differences in the relative positions of chemical and electrical synapses in ALM vs PLM. In ALM, the electrical and chemical synapses are located close to each other (He et al., 2026). Whereas in PLM, they are 250 m apart.

**Fig 8.**
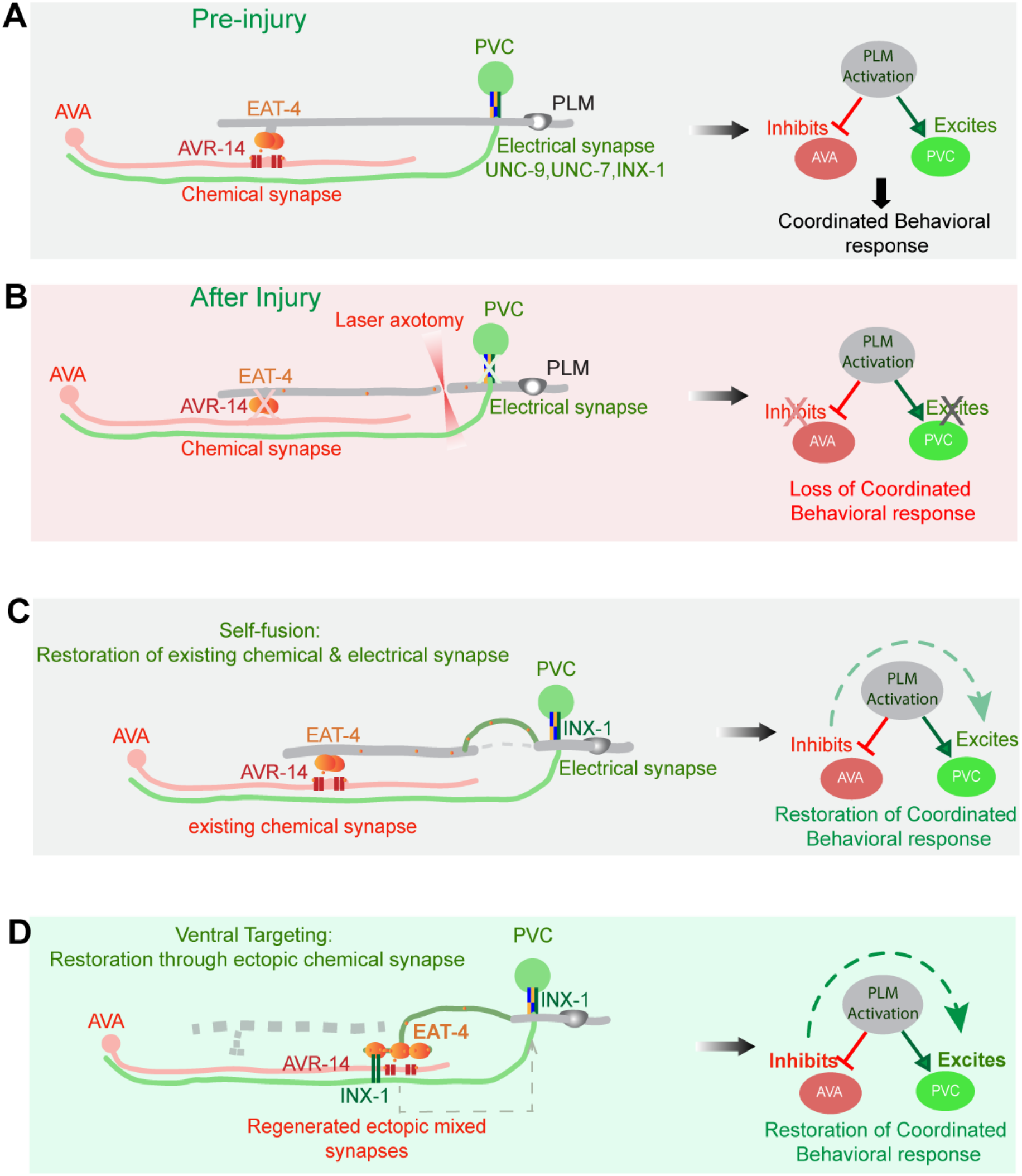
**Restoration of sensory function of PLM through remodeling of synaptic connectivity between PLM and postsynaptic interneurons**: **A)** Coordinated neurotransmission through the inhibitory chemical synapse PLM-AVA and the excitatory electrical synapse PLM-PVC is required for successful sensory function involving the posterior touch neuron. This response is perturbed by **B)** PLM axon injury and restored in regeneration events such as **C)** ‘fusion’ and **D)** ‘ventral targeting’. In the ‘ventral targeting’ event, components of both chemical and electrical synapses appeared at new locations along the ventral nerve cord, restoring function at both synapse types. Chemical neurotransmission between PLM and AVA is critical for recoupling of chemical and electrical connectivity during neurite regeneration.

The chemical synapse’s role in posterior touch response is to better coordinate the motor response. This coordinating role for inhibitory connections is seen in reflex actions in various organisms, including humans. For example, in the knee-jerk reflex circuit, the DRG neuron conveys sensory stimuli to inhibitory interneurons in the spinal cord that inhibit the flexor muscle for balance (Sandrini et al., 2005, Derderian et al., 2023).

We have further studied how the relationship between these chemical and electrical synapses changes in adulthood. First, we found that axotomy severely perturbs communication through these synapses, which then recovers as axons regenerate. We have seen that, in both self-fusion and ventral targeting events, communication to PVC and AVA is restored (Fig. 8).

This is consistent with the behavioural recovery that is reported in the case of PLM axon regeneration (Abay et al., 2017, Basu et al., 2017, Basu et al., 2021). In case of fusion events, regaining communication between PLM and AVA indicates that the distal axon containing the synaptic branch is completely salvaged by the self-fusion process (Fig. 8), as predicted by earlier studies (Abay et al., 2017, Basu et al., 2017). Our findings provide direct evidence that axonal fusion completely repairs the injured neuron anatomically, physiologically, and behaviourally.

In ventral targeting events, the distal end containing the synaptic branch degenerates, and the regrowing axon rewires at ectopic locations along the ventral nerve cord (Basu et al., 2021, Kumar et al., 2021, Behera and Ghosh Roy, 2026). Since the neurite of the postsynaptic AVA neuron is also located along the ventral cord, it was postulated that the regenerated PLM axon makes ectopic synapses with the AVA (Fig. 8). Regaining the inhibitory activity in AVA in ‘ventral targeting’ events also supports this hypothesis. Additionally, enrichment of the glutamate-packaging machinery involving EAT-4 supports the formation of ectopic inhibitory synapses between PLM and AVA at ectopic contact sites. In both peripheral and central axon regeneration events in vertebrate injury models, functional recovery correlates with synapse regeneration (Zhang et al., 2025, Becker et al., 1997, Oliphint et al., 2010). Like our observation for ventral targeting, regulation of axon guidance cues is key for proper targeting of RGC axons to the tectum area (Delpech et al., 2024). Our finding that the machinery for inhibitory communication between PLM and AVA plays an instructive role in restoring electrical communication between PLM and PVC is interesting (Fig. 8D). This suggests that two uncoupled synapses may become coupled during ventral targeting events. This is further reinforced by the appearance of specific puncta of hemichannel subunit INX-1 along the ventral cord, where EAT-4 puncta are also located (Fig. 8D). It will be interesting to see whether other components such as UNC-7 or UNC-9 also appear along the ventral nerve cord along with INX-1 during the rewiring process. Also, whether this reappearance of the electrical synapse in the ectopic location is dependent on chemical neurotransmission between PLM and AVA remains to be explored. However, there is evidence for ectopic gap junctional coupling in adult motor neurons in rats following injury (Chang et al., 2000). Our study indicates that although chemical communication does not influence electrical synapses early in life, it plays a regulatory role in electrical synapse remodelling, as seen early in development in AVM and ALM neurons (He et al., 2026). Ventral targeting through new synapse formation leads to hyperactivity in both chemical and electrical connections.

Previous studies also suggested that reinnervation can lead to hyperactivity in synaptic areas of the cat spinal trigeminal nucleus following rhizotomy (Wilson et al., 1988). Synaptic modification or formation of new synapses in the ventral cochlear nucleus following inner ear damage leads to hyperactivity (Kraus et al., 2009). Nevertheless, formation of new synapses during axon regeneration, which leads to functional restoration, is an exciting avenue that will allow dissection of machinery needed for synapse regeneration in adulthood versus synapse development.

## Methods and Materials

### *C. elegans* strains and growth conditions

All *Caenorhabditis elegans* strains were maintained on nematode growth medium (NGM) agar plates seeded with OP50 Escherichia coli at 20 °C, using standard culture procedures (Brenner, 1974). Different strains used in this report are provided in the accompanying table (Table S1). For optogenetic experiments, we prepared all-trans-retinal (ATR) plates with 10 mM ATR in the OP50 bacterial suspension, as described previously (Schild and Glauser, 2015). Plates without ATR were used as Controls for both Optogenetic behaviour and the GCaMP imaging (Schild and Glauser, 2015).

### Construction of new transgenic strains

Chrimson: To express Chrimson selectively in touch receptor neurons, plasmid #107745, containing Pmec-4::Chrimson::SL2::mCherry::unc-54 (Liu et al., 2018), was injected into the N2 background at 15 ng/µL to generate the extrachromosomal array *shrEx208*. The transgene was subsequently integrated by ultraviolet trimethylpsoralen treatment to generate the *shrIs3* integrated line (Kage-Nakadai et al., 2012).

EAT-4::pHluorin: The *tbIs433* carries an integrated *mec-4*p::EAT-4::pHluorin transgene, which expresses the vesicular glutamate transporter–pHluorin reporter in touch receptor neurons. To generate the construct, the promoter of *mec-4* gene was subcloned into the *sra-6*p::EAT-4::pHluorin plasmid (Ventimiglia and Bargmann, 2017), in place of the *sra-6* promoter. Transgenic lines were generated by microinjection into young adult hermaphrodites. The *mec-4p*::EAT-4::pHluorin plasmid was injected at 10 ng/µL with the co-injection marker *myo-2p*::mCherry (10 ng/µL) and pBluescript II SK(+) (180 ng/µL). The extrachromosomal array was integrated into the genome by UV irradiation. The integrated strain was backcrossed six times into N2 Bristol background.

### Optogenetic behavioural assay

We recorded behaviour using a Leica M165 FC stereomicroscope equipped with a Leica MC120 camera at 2× magnification. Animals expressing Chrimson under the *mec-4* promoter were illuminated over the entire field with 540/80-nm light using a Leica lamp, guided by optical fibre. We delivered optical stimulation at 560 nm with an intensity of 1600 mW/cm² for 3 s, with an illumination diameter of 1.25 cm. This stimulation condition was selected because it produced responses in the greatest proportion of animals under the experimental conditions. Videos were approximately 20 s in duration, with stimulation initiated 10 s after the beginning of recording (Video S1). Videos were acquired at approximately 5 frames/s. Worm trajectories were manually tracked in ImageJ to calculate the speed. Behavioural responses were evaluated using movement direction and the speed index, defined as:

Speed index = speed before stimulation/speed after stimulation

A ‘reversal’ or ‘forward response’ was defined as a transition from head-forward locomotion to tail-forward locomotion. A Forward response was defined as continued head-forward locomotion accompanied by an increase in speed after stimulation, corresponding to a speed-index value greater than 1. No response was defined as continued head-forward locomotion without increase in speed after stimulation. (Mostly seen in Control plates worm without ATR, Fig. 1E)

### Optogenetic stimulation of the PLM combined with GCaMP imaging

GCaMP recordings were performed using a Nikon AXR confocal microscope. We used a 5% low-melting-point agarose solution prepared in an M9 buffer to form an agarose pad on a glass slide. Three to four worms were immobilized with 2 µL levamisole hydrochloride on agar pad. For imaging the AVA neuron while stimulating PLM, using an eyelash tool, animals were positioned in a horseshoe configuration so that the head and tail were adjacent, allowing PLM, and AVA to be visualised simultaneously in the same field of view under a 60× objective lens (Fig. S2A). The region of interest (ROI) encompassing the PLM cell body was identified while scanning the PVC cell body expressing GCaMP using a 488 nm laser combined with differential-interference-contrast (DIC) (Fig. 1B). The PLM cell body (Arrow, Fig. 1B) can be easily located under DIC near the PVC cell body. The circular ROI for the stimulation of the PLM cell body with a 561-nm laser was 20 µm diameter. PLM identity was subsequently confirmed by mCherry expression (#3 in Fig. 1B) after GCaMP recording.

Each recording began with 10 s of 488-nm image acquisition to establish baseline GCaMP fluorescence. This was followed by 3 s of 561-nm PLM stimulation and a subsequent 10- or 60-s acquisition period to monitor the GCaMP response in either PVC or AVA (Video S2 & S#3). Neutral-density stimulation was used to control the timing and sequence of stimulation, with a dwell time of 3.2 µs/pixel and two iterations. The 561-nm stimulation was delivered using the AX stimulation setting at 15% laser power. When GCaMP recording was combined with axotomy of PLM expressing mCherry, the axon regeneration pattern was imaged using a 561 nm laser following optogenetics cum GCaMP acquisition to prevent premature activation of Chrimson present in PLM (Fig. 5 & 6).

### Analysis of GCaMP dynamics

GCaMP fluorescence was quantified using ImageJ software. We manually defined cell-body ROIs for AVA and PVC and measured mean fluorescence intensity. We measured background fluorescence using a matched background ROI and subtracted it from the corresponding cell-body measurements. For each experiment (Video S2&3), baseline fluorescence, (F_0_), was calculated as the mean background-subtracted fluorescence during the pre-stimulation period. For each frame, the change in fluorescence was calculated as:

[ΔF/F_0_] = (F-F_0_)/F_0_, where (F) is the background-subtracted fluorescence at that time point. All statistical comparisons were performed using normalized ( F/F_0_) values (Fig. 2C-E) as done before (Ghosh-Roy et al., 2010). For PVC, we quantified the peak excitatory response as the [ΔF/F_0_] maximum value (Fig. 2F-H). For AVA, we quantified the peak inhibitory response as the [ΔF/F_0_ minimum value (Gat et al., 2023). Data processing was performed in Microsoft Excel.

### Gentle Touch Assay

The gentle-touch assay (Chalfie et al., 2014, Chalfie et al., 1985, Chalfie and Sulston, 1981) was used to evaluate the mechanosensory function of PLM neurons in wild-type and mutants affecting their chemical and electrical synapses. The gentle-touch assay was also performed at various time points after injury to assess the relationship between axon regeneration and mechanosensory function of PLM (Basu et al., 2017). Animals received 10 alternating anterior and posterior touches using an eyelash tip, and reversal responses were scored for each stimulus. A response was defined as a half-body reversal and scored as 1; absence of a response was scored as 0. Anterior touches were delivered while animals moved forward, whereas posterior touches were delivered while animals moved backward (Basu et al., 2017, Behera and Ghosh Roy, 2026). The posterior touch response index (PTRI) was calculated for each animal as the number of responses divided by the total number of posterior stimuli (Fig. 4A-B).

Non-reversal responses were further classified as “pause” and “ignore” (video S6). A “pause” response was defined as cessation or pausing of backward locomotion after posterior touch (video S6). An “ignore” response was defined as continued backward locomotion without an observable response to the touch stimulus (Fig. 4E). Backward locomotion was induced by anterior touch except in NBR383 *amz60 [FRT3::unc-7::FRT3], amz18 [FRT::inx-1a::FRT], amzEx111 [mec-4p::FLP, mec-4p::GFP],* and *eat-4(ky5)* animals. Because these strains did not reliably respond to eyelash stimulation, we induced the backward movement by tapping the plate.

### Axotomy and Neuron ablation

Axotomy experiments were performed in fourth-larval-stage (L4) animals. Worms were immobilized on 5% agarose pads using 2 µL of 0.1-µm-diameter polystyrene beads (catalogue no. 00876-15; Polysciences), as described previously (Basu et al., 2017). Neuronal ablation experiments were performed at either the L2 or L4 stage.

GFP- or mCherry-labelled neurons were visualized and axotomized or ablated using a Bruker ULTIMA two-photon microscope. PLM imaging and axotomy were performed with a 60× water-immersion objective (NA 1.1). A 920- or 1000-nm laser was used for visualization of the cell body and axon, and a 720-nm laser was used for axotomy. PLM axons were severed at approximately 50 or 100 µm from the cell body, or at the synaptic region, generating a 7–10-µm gap. The cutting laser was operated at a Pockels-cell value of 300 with a 40-ms irradiation pulse. The lateral and axial point-spread functions were approximately 400 nm and 1.5 µm, respectively. Only one PLM neuron—left or right—was severed in each experiment.

Following axotomy, animals were subjected to gentle-touch or optogenetic behavioural assays. GCaMP recordings were performed after 3 h of recovery, and an additional behavioural assessment was performed 24 h after axotomy, following the previously described experimental framework (Basu et al., 2017).

For neuronal ablation, the laser was applied to the neuronal cell body using a Pockels-cell value of 450 and a 150-ms irradiation pulse.

For: Figure 1, Figure 2(I,J,K,L), Figure 4(A,B,E) Figure 5, Figure 6,

### MicroPoint laser axotomy

In selected experiments, axotomy was performed using a MicroPoint laser system (Andor, Oxford Instruments), a pulsed nitrogen-pumped tuneable dye laser with an operating wavelength range of 365–656 nm. A 100× oil-immersion objective (NA 1.4) was used. All other axotomy parameters were identical to those described for two-photon laser axotomy.

### Axon regeneration parameters and analysis

Regenerated PLM axons were imaged 24 h after axotomy using a Nikon AXR confocal microscope. Animals were immobilized with 2 µL levamisole hydrochloride (Sigma, L0380000) on 5% agarose pads and imaged using a 60× oil-immersion objective (NA 1.42). PLM axons labelled with GFP in the muIs32 background were imaged using 488-nm. For GFP imaging, the laser power was 3%, with gain 20 and offset 0. Image stacks were acquired with a 1-µm z-step interval.

We classified regeneration patterns using previously established criteria (Basu et al., 2021, Behera and Ghosh Roy, 2026). Fusion was defined by preservation of the distal axon and reconnection of the regenerating proximal axon with the distal fragment in the same anatomical plane (Fig. 5A), (Ghosh-Roy et al., 2010, Neumann et al., 2011, Neumann et al., 2015, Basu et al., 2017). When the regrowing proximal axon turns ventrally and fasciculate along the ventral nerve cord, it was classified as a ‘ventral targeting’ event (Fig. 5A) as described before (Basu et al., 2021). Regrowth length was measured from z-stacked images using the Simple Neurite Tracer plugin in ImageJ.

### Axon regeneration combined with GCaMP imaging

PLM axons labelled with mCherry in the shrIs3 background were imaged using 561-nm excitation, respectively. For mCherry imaging, the laser power was 10%, with gain 20 and offset 0. Image stacks were acquired with a 1-µm z-step interval. The images were acquired only after the GCaMP imaging

For: Fig. 5 & 6

### Confocal microscopy for various reporters

EAT-4::pHluorine and INX-1::tagRFP imaging

We immobilized worms with 2 µL levamisole hydrochloride (Sigma, L0380000) on 5% agarose pads. EAT-4 was fluorescently tagged specifically in PLM using strain tbIs433, which carries myo-2p::mCherry and mec-4p::EAT-4::pHluorin.

EAT-4::pHluorin localization before injury and 48 h after injury was imaged using a Nikon AXR confocal microscope with 488-nm excitation, 540% laser power, gain 4545, and a 100× objective (NA 1.45). PLM reporter mCherry was imaged at 3% laser power and gain 30.

Intensity measurement was done using a freehand line ROI (20 μm) to measure the ratio of EAT-4:phluorin normalized to the mCherry intensity at the ventral nerve cord (in case of Non-ventral targeting events regenerating neurite), anterior neurite (illustration in Fig.7 D)

INX-1::tagRFP puncta were imaged using a Nikon AXR confocal microscope with 561 nm excitation, 12% laser power, gain 30, and a 60x objective(NA. 1.42). The PLM reporter GFP was imaged at 5% laser power and gain-18 with sequential imaging and minimal crosstalk.

Mean Intensity measurement along the neurite, Puncta Quantification, and Intensity measurement were done using a line ROI (20 μm) with the ratio of INX-1:tagRFP puncta normalized to the GFP intensity at the ventral nerve cord (in case of Non-ventral targeting events regenerating neurite), anterior neurite, and near cell body. The criteria for puncta quantification were that the peak intensity of the INX-tagRFP should be greater than 0.05. The distance between the puncta is measured by a line ROI between the two puncta. (Illustration in Fig. S7C)

RAB3:mCherry: *tbIs322 mec-4p::Rab-3::mCherry* worms were immobilized on a 5% agarose pad with 10 mM levamisole and imaged using Nikon Confocal AXR microscope. Images captured with 100× oil-immersion objective at 561nm laser (Power 10%, Gain 20%) (NA 1.45) Image stacks were acquired with a 1-µm z-step interval.

Intensity measurement was done using a freehand line ROI (20 μm) to measure the ratio of RAB3:mCherry normalized to the GFP intensity at the ventral nerve cord .

### Statistics

All statistical analyses in this article were performed using GraphPad Prism software (version 10.2.3). Comparisons among three or more groups were carried out using non-parametric analysis of variance (ANOVA) followed by Tukey’s multiple comparison test. The chi-square test was applied to evaluate percentage distributions across multiple sets in contingency plots. F-test was performed to compare the variance in groups with similar mean in Figure 7 For each figure, n (sample size) and N (number of independent replicates) are indicated within the panels and corresponding legends.

## Supporting information

Combined supporting file

## Acknowledgments

We thank NBRC, Japan, and the Caenorhabditis Genetics Centre (CGC) for strains. CGC is supported by the NIH Office of Research Infrastructure Programs (P40 OD010440). We thank Shirshendu Dey and Swagata Dey for maintaining the 2-photon and micro-point UV laser set-up, respectively. We thank Meital Oren-Suissa from the Weizmann Institute of Science for gifting us various strains related to the *avr-14* gene. We also thank Kavita Babu for the strains. This work is supported by the NBRC core fund from the Department of Biotechnology, The India Alliance DBT Wellcome Senior fellowship (Grant #IA/S/22/1/506243) and a grant from Science and Engineering Research Board (SERB: CRG/2019/002194) to Anindya Ghosh-Roy. Sandhya P Koushika is supported by the Grant DAE (1303/2/2019/R&D-II/DAE/2079), and Abhishek Bhattacharya is supported by the DBT Wellcome Trust India Alliance (IA/I/20/2/505211) and the Department of Atomic Energy, Government of India (Project Identification No. RTI-4018).

## Author Contributions

Dhyey Vyas, Sibaram Behera and Anindya Ghosh-Roy designed experiments. Dhyey Vyas performed all the experiments, including genetic crosses, the touch response assay, the optogenetic behavioural assay, optogenetic cum GCaMP confocal imaging, axotomy/ablation, axon regeneration assays, live imaging of the EAT-4 reporter, and data analysis. Sibaram Behera optimised the optogenetics cum behavioural set-up, generated crimson transgenic reagents and confirmed the transgenics with behavioural tests. Pallavi Singh performed axon injuries in various experiments. Badal Singh Chauhan, Atal Vats, Abhiskek Bhattacharya, and Sandhya Koushika contributed to the new reagents and analysis. Dhyey Vyas and Anindya Ghosh-Roy wrote the manuscript.

