## Supplementary material for "Anatomically Segregated Chemical and Electrical Synapses Become Coupled Through Axon Regeneration": Combined supporting file

**7 Supporting Figures**

**6 Supporting videos**

**1 Table**

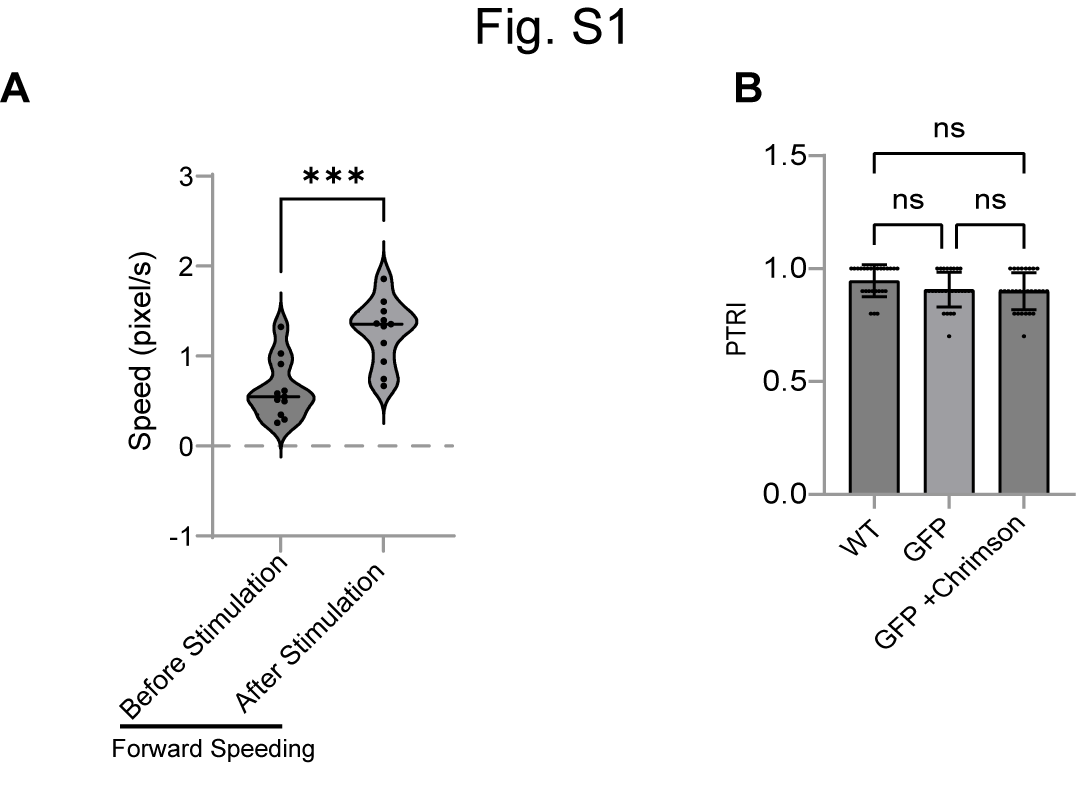

**Fig. S1, Related to Fig. 1: Optogenetic stimulation of PLM neuron**

**A)** Violin plot showing speed of the worm “before” and “after” whole-field stimulation of worms with 560 nm light on an NGM plate, in the case of forward-speeding events (N = number of biological replicates, 3, n = number of worms, 11). **B)** Bar graph showing Posterior touch response index (PTRI) from the gentle touch assay done on the wild-type, *musIs32*(*mec-7p*::GFP), and *musIs32* (*mec-7p*::GFP) *+ shrIs3* (*mec-4p*::Chrimson: SL2:mCherry) genetic backgrounds. N = 3, n = 25. Statistics for A) Paired T-Test and B): one-way ANOVA with Tukey’s test for mean comparison; p-value: * <0.05; p-value: ** <0.001; p-value: *** <0.0001.

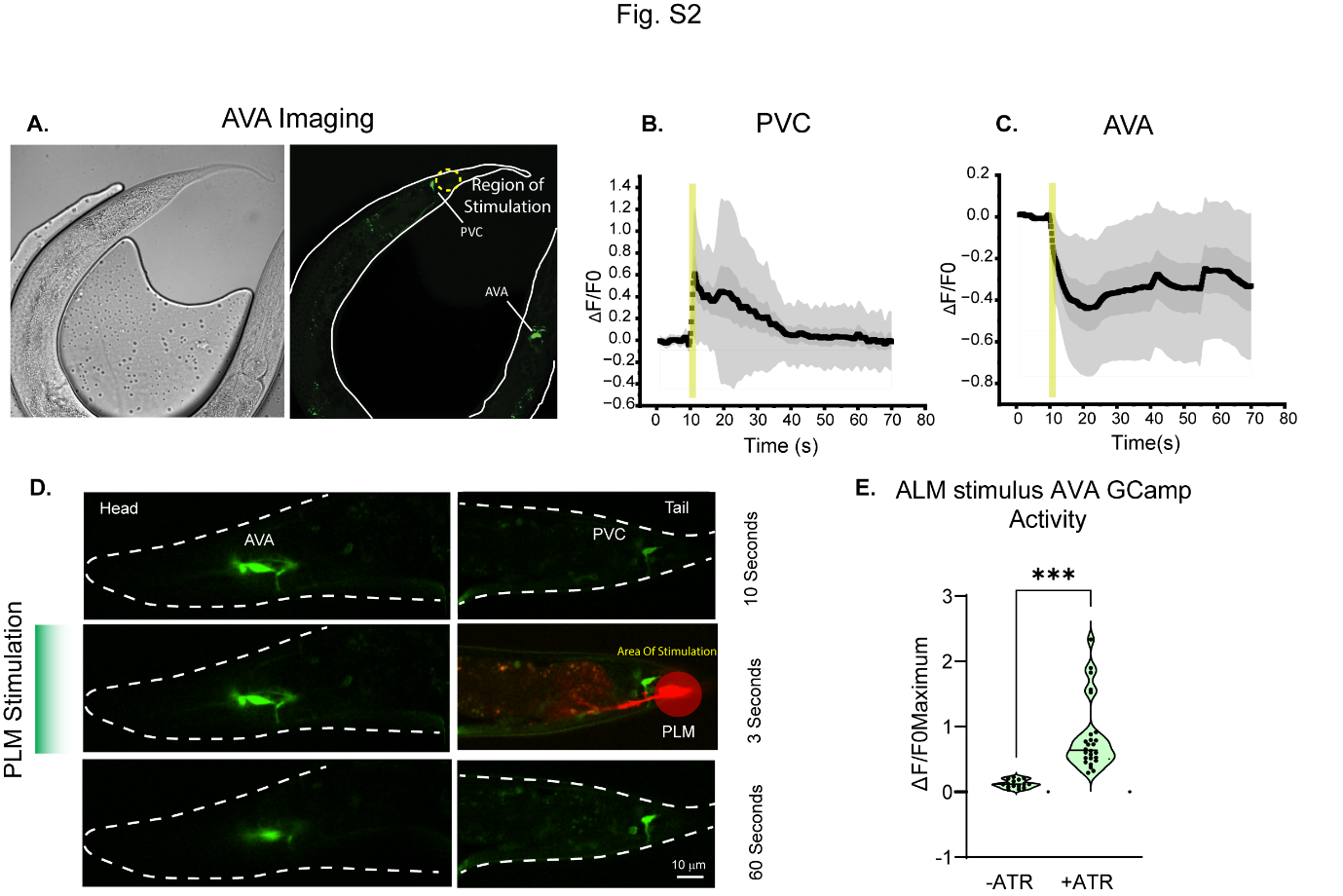

**Fig. S2, Related Fig. 2: Optogenetic stimulation of PLM combined with GCaMP3 imaging in PVC and AVA.**

**A)** Confocal fluorescence plus DIC Image showing AVA, PVC, and the region of stimulation encompassing the PLM cell body in the same field of view. The worms were mounted in a specific arrangement to bring both AVA and PLM neurons into the same field of view. **B-C)** The average plots corresponding to the time vs. GCaMP3 fluorescence (ΔF/F_0_) kinetics in PVC and AVA are shown. The black line is the average, the darker grey region is the standard deviation, and the lighter grey region is the standard error**. D)** The confocal snapshots of the GCaMP3 signal in AVA and PVC before, during and after stimulation of the PLM (red colour) done in the strain *shrIS3* [*mec*-4p::Chrimson::SL2::mCherry]; *goeIs5* [*nmr-1p*::GCaMP3.35]. Cell body as described in Fig. 1A-G. **E)** The violin plot shows the GCaMP3 intensity ratio (ΔF/F_0_ maximum) at a time point when the maximum increase in GCaMP3 fluorescence was seen in the AVA neuron upon stimulation of the ALM cell body. N = biological replicates, 3, n = number of worms, 15-26. Statistics: unpaired t-test; p-value: * <0.05 p-value: ** <0.001; p-value: *** <0.0001.

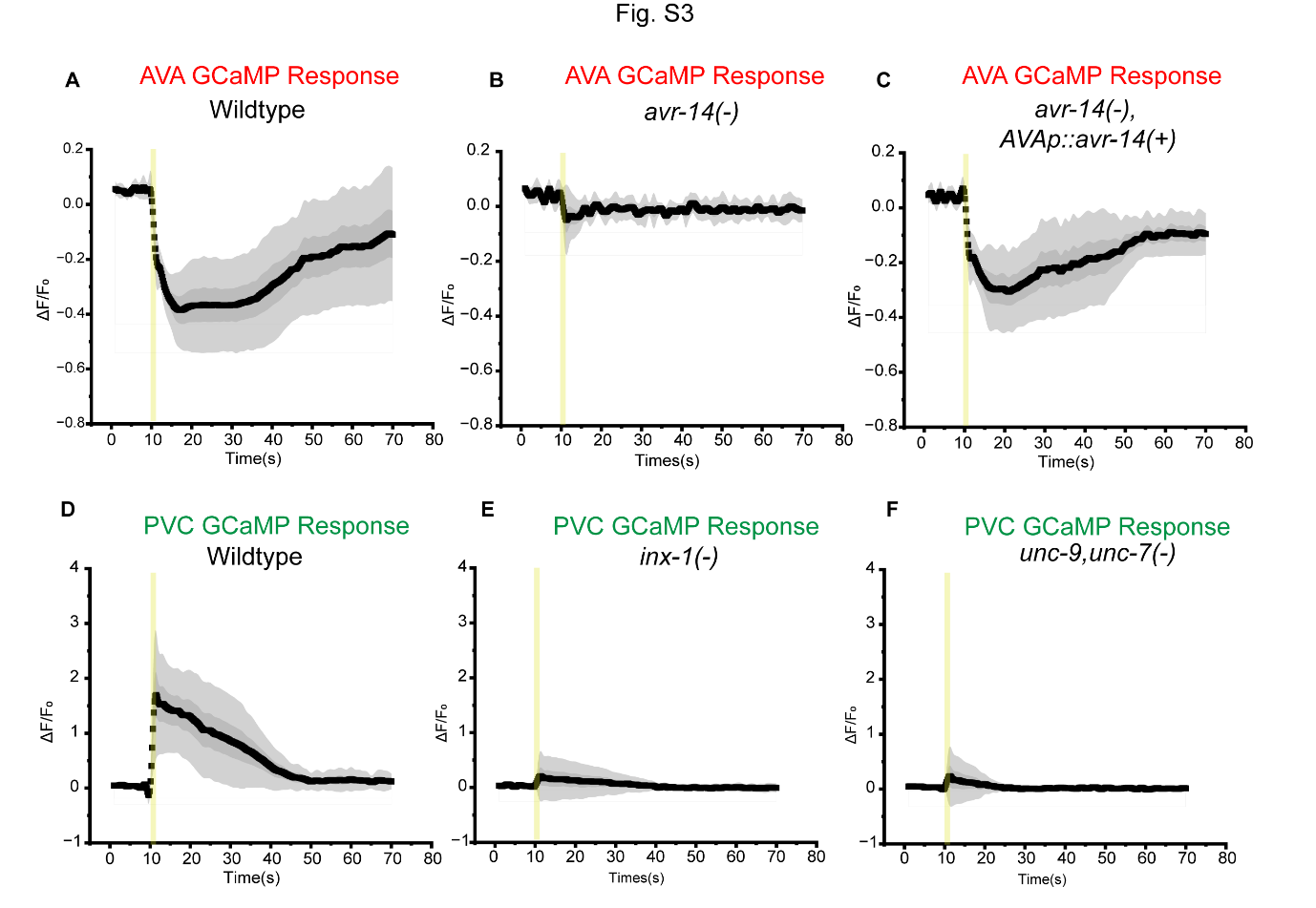

**Fig. S3, related to Fig. 3: Perturbation of chemical and electrical synapses using genetic mutants**.

**A)-F)** Average ΔF/F_0_ graph vs time for AVA GCaMP3 response in **A)** wild-type, **B)** *avr-14(ad1302);* and ***C)*** *avr-14 (ad1302), etyEx140[flp-18p::avr-14(cDNA-first6exons)::avr-14(gDNA from exon6 to end)]* and for PVC GCaMP3 response in **D)** wild-type, **E)** *inx-1(amz11),* **F)** *unc-9(fc16), unc-7(e5)* double mutant*.* The black line shows the average value. The Dark grey line shows the standard deviation, and the light grey line shows the standard error. The green line indicates PLM stimulation.

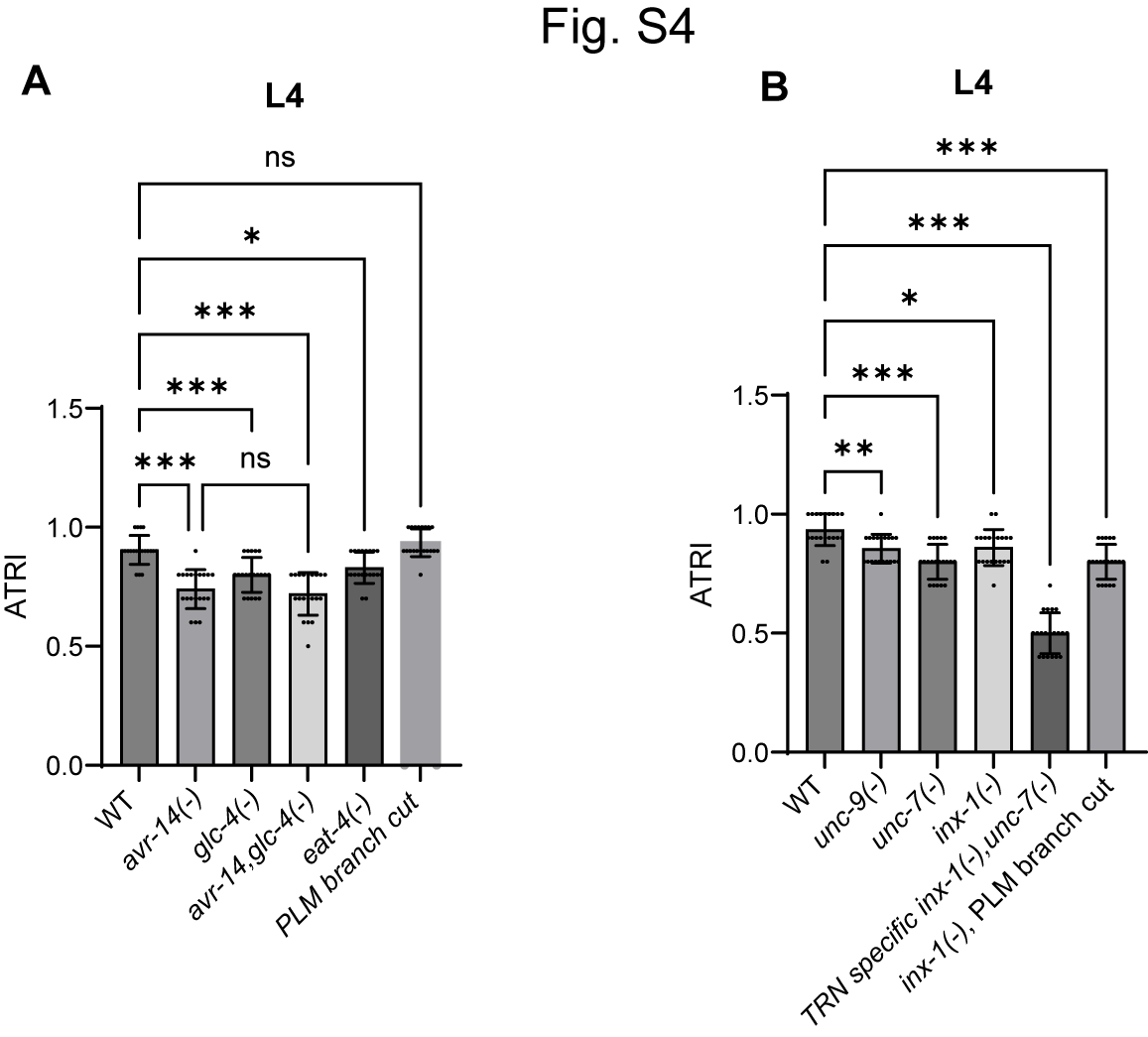

**Fig. S4, related Fig. 4: Touch response assay in the mutants affecting either chemical and electrical synapses in PLM**. **A-B)** Bar graph showing the Anterior touch response index (ATRI) values in **A)** *avr-14(ad1302), glc-4(ok212), eat-4(ky5), avr-14(ad1302) glc-4(ok212)* double mutant*.* PLM Branch cut (defined as laser injury on the PLM neurite forming a synapse in the ventral nerve cord), **B)** *unc-9(e101), unc-7(e5), inx-1(amz11),* PLM-specific *inx-1* and *unc-7* double mutant *(amz60 [*FRT3::*unc7*::FRT3]*, amz18[*FRT::inx1a::FRT]*, amxEx111[mec4p*::FLP, *mec4p*::GFP*].* PLM branch cut in *inx-1(amz11)*. N= biological replicates, 3, n= number of worms, 20. Statistics: One-way ANOVA with Tukey’s test; p-value: * <0.05; p-value: ** <0.001; p-value: *** <0.0001.

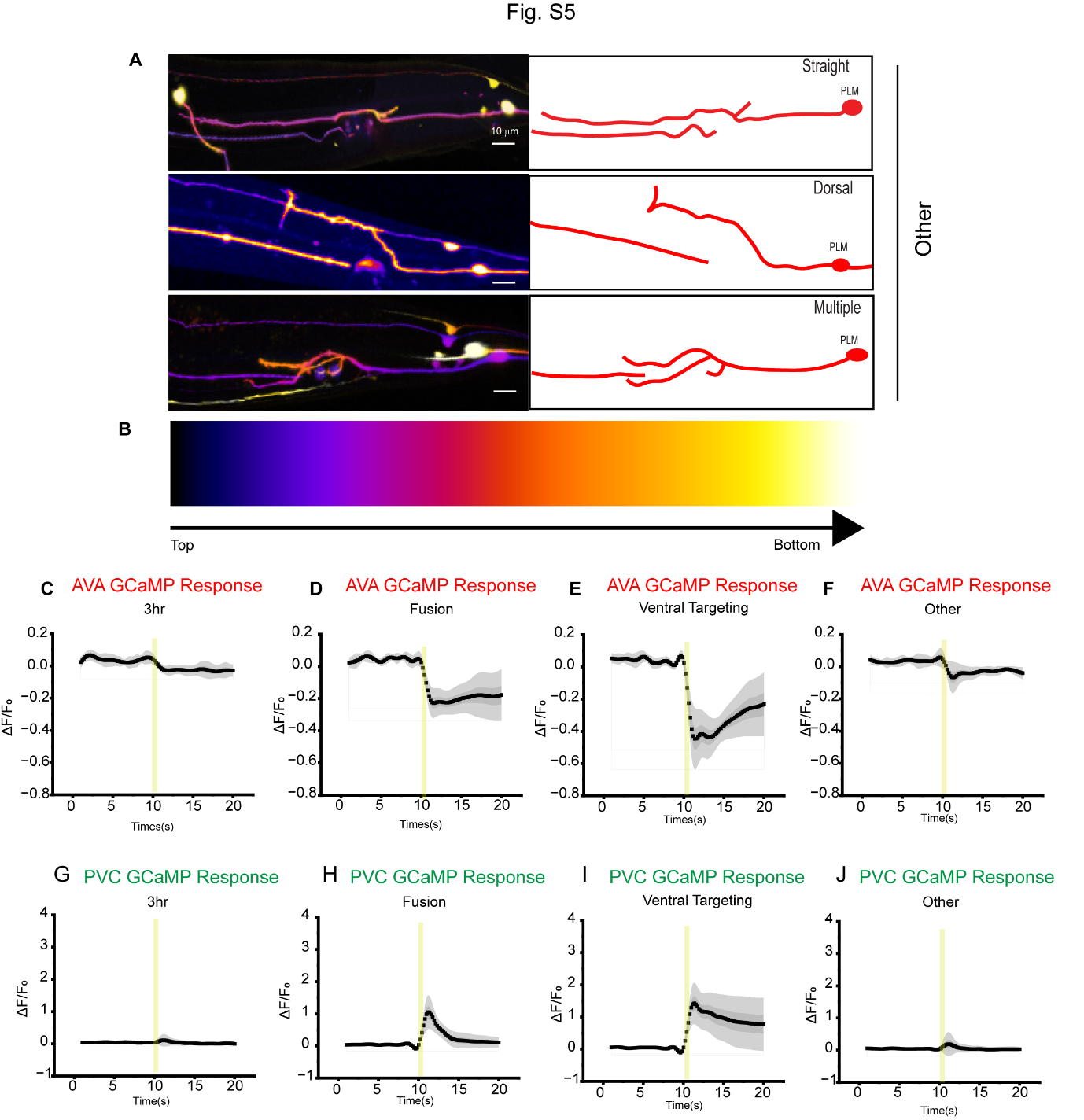

**Fig. S5, related to Fig. 5: Correlation of neurotransmission through chemical and electrical synapses in PLM with the axon regeneration pattern**.

**A-B)** The pseudo-coloured depth-coded z-stacked representative confocal images of the regeneration pattern group including proximal axon regrowing in a straight direction (Straight), towards the dorsal side (Dorsal), and regrowing multiple small branches (Multiple). **C) - J)** Average ΔF/F_0_ graph vs time for AVA GCaMP3 response to PLM stimulation for **C)** 3 hours after injury, **D)** Fusion, **E)** ventral; and **F)** other regeneration types, and for PVC neurons on PLM stimulation for **G)** 3 hours after injury; **H)** Fusion; **I)** Ventral and **J)** other types of regeneration patterns.

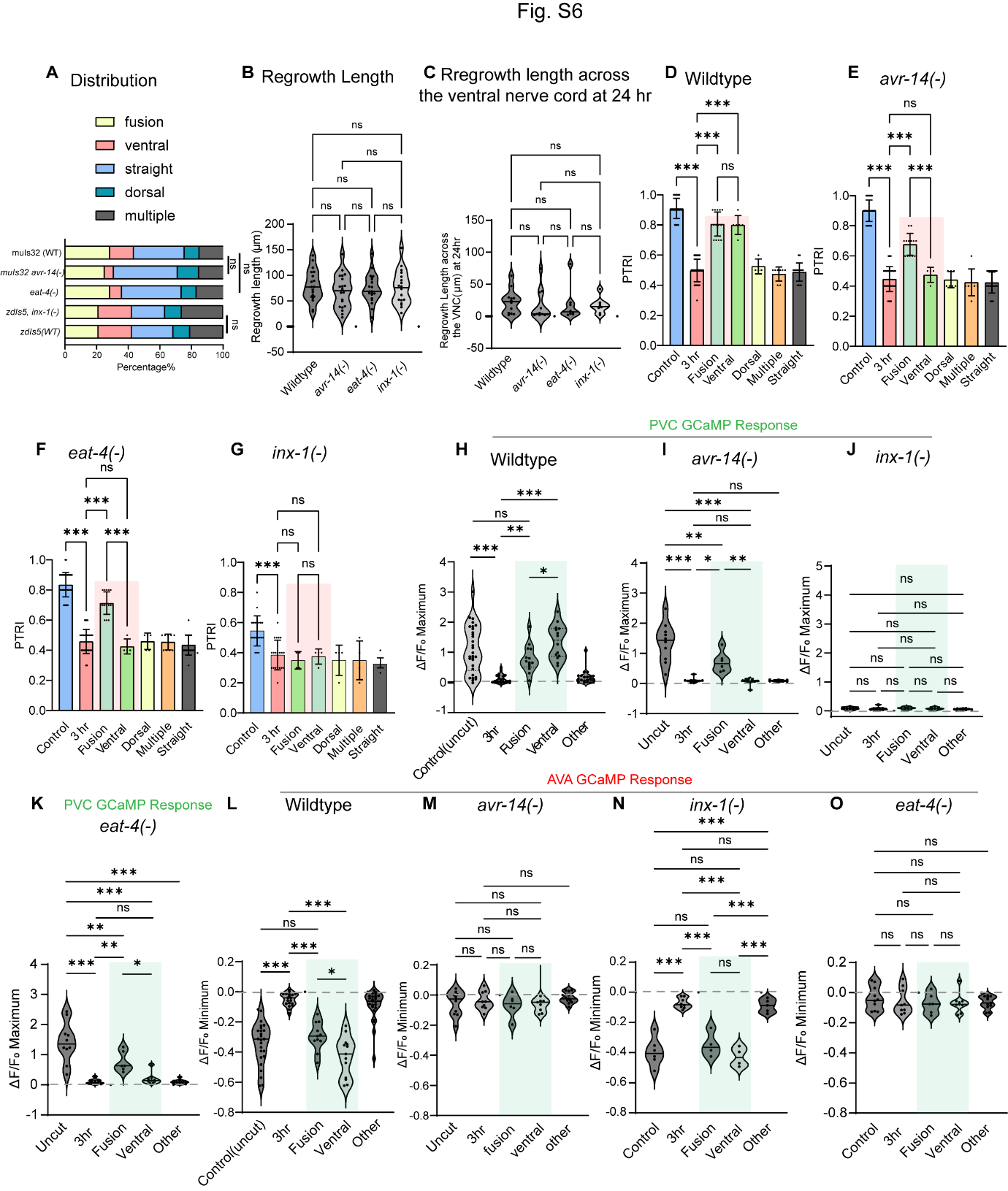

**Fig. S6, related to Figure 6: Remodelling of chemical and electrical synapses after regeneration in case of *avr-14(-), eat-4(-), and inx-1(-)*. A)** Distribution of different types of regenerating events in for wildtype*,* *avr-14(ad1302), eat-4(ky5), and inx-1(amz11).* **B)** The violin plots show the regrowth length of regenerating neurites along the ventral nerve cord in the case of ventral targeting events in *avr-14(-), eat-4(-), and inx-1(-)* at 24 hours. N=3, n=18-20. **C)** The total regrowth length of regenerating neurites for all types of regenerating events (except fusion) at 24 hours. N=3, n= 8-12. **D) - G)** Bar graphs show PTRI from gentle touch assay with **D)** wildtype (N=5, n=6-59), **E)** *avr-14(ad1302),* (N=5, n=9-69)*,* ***F)*** *eat-4(ky5),* (N=5, n=7-75), *and* ***G)*** *inx-1(amz11)*, (N=3, n=4-20), in 3 hours and 24 hours after injury with different types of regeneration patterns. **H) - K)** Violin plot shows the GCaMP3 intensity ratio (ΔF/F_0_ maximum) at a time point when maximum increase in GCaMP3 fluorescence was seen in PVC neuron in case of uncut, 3 hours after laser injury, and after 24 hours of injury in different types of regeneration patterns like Fusion, Ventral targeting, and others in the case of **H)** wildtype (N = 5, n = 14-25), **I)** *avr-14(ad1302),* (N = 3, n = 6-11)*,* **J)** *eat-4(ky5),* (N = 3, n = 6-11)*, and* **K)** *inx-1(amz11), (N = 3, n = 4-8)*. **L) - O)** Violin plot shows the GCaMP3 intensity ratio (ΔF/F_0_ minimum) at a time point when maximum decrease in GCaMP3 fluorescence was seen for in AVA in case of uncut, 3 hours after laser injury, and after 24 hours of injury in different types of regeneration patterns like Fusion, Ventral targeting, and others in the case of **L)** wildtype (N = 5, n = 9-25),, **M)** *avr-14(ad1302),* (N = 3, n = 6-11)*,* **N)** *eat-4(ky5),* (N = 3, n = 6-11)*, and* **O)** *inx-1(amz11), (N = 3, n = 4-8).* Statistics: One-way ANOVA with Tukey’s test: p-value: * <0.05; p-value: ** <0.001; p-value: *** <0.0001.

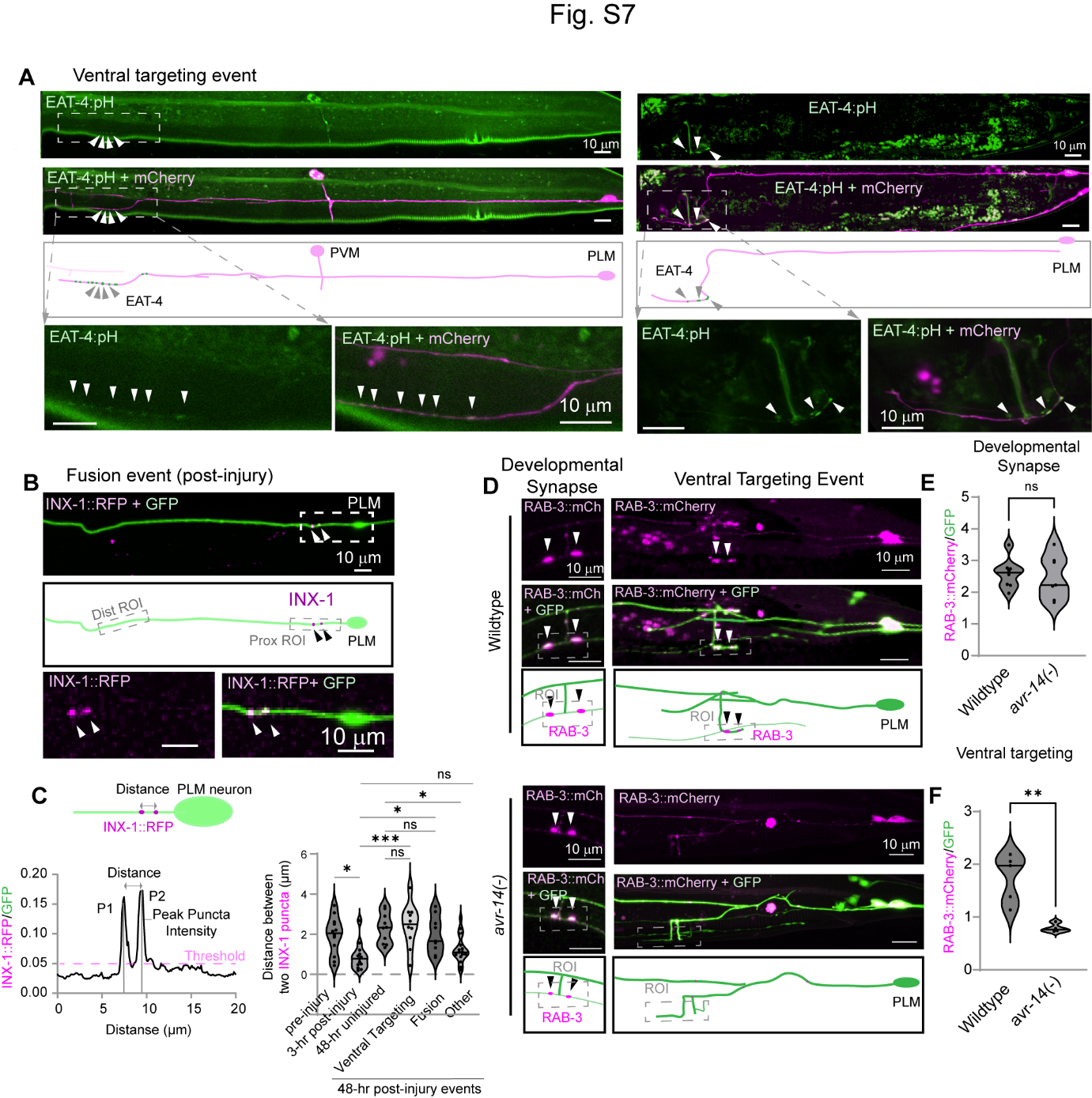

**Fig. S7: Alteration of EAT-4, RAB-3 and INX-1 localization during neurite regeneration**. **A)** Confocal images and illustrations showing the localization of endogenously tagged EAT-4::pHluorin in the case of a ventral targeting event after 48 hours of injury; PLM neurites were marked by mCherry expression. White boxes in the main images are shown as zoomed images below the main image with an illustration. The genetic background of the worm is described as *tbIs433* [*mec-4p*::*eat-4*::pHluorin + *myo-2p*::mCherry]. The PLM neuron was tagged with mCherry (*shrIs3* [*mec-4p*::Chrimson:SL2::mCherry]. **B)** Confocal image and Illustration showing the punctate localization of endogenously tagged INX-1 with tagRFP (*amz01* [*inx-1a*:: tagRFP]) in the Fusion event after 48 hours of injury; PLM neurites were marked by GFP expression. White boxes in the main images are shown as zoomed images below the main image with an illustration. **C)** Illustration (top left) determining distance between two INC-1 puncta, Representative graph (bottom left) of intensity from the ratio of INX-1::tagRFP normalized to the GFP intensity near the cell body vs distance, and quantification (right) of distance between two puncta of INX-1::RFP in cases of uninjured, 3 hrs after injury, and different types of regeneration patterns. P1 and P2 denote puncta 1 and puncta 2. The horizontal grey line between two puncta is used for distance measurement. The vertical grey line at the peak of the puncta is used for peak intensity measurement. The magenta line is the threshold for the puncta count. N = biological replicates, 5 , n = number of worms, 10-17. **D)** Confocal images and illustrations of RAB-3::mCherry (*tbIs227 [mec-4p::*mCherry*::RAB-3; unc122p:*:GFP*])* localization in the PLM developmental synapse and Ventral targeting event, for wild-type and *avr-14(ad1302)* mutant backgrounds. The PLM neuron was tagged with GFP (*muIs32[mec-4p*::GFP]). The white arrowheads show RAB-3::mCherry puncta along the ventral nerve cord in ‘developmental synapse’ and ‘ventral targeting’ events. ROI denotes a 20 μm line ROI on the ventral nerve cord used for quantitative measurement of RAB-3::mCherry and GFP intensities. **E) & F)** Violin plot of mean intensity from the ratio of RAB-3::mCherry normalized to the GFP intensity at the ventral nerve cord in the case of **E)** Developmental synapse (N = 3, n = 7-8) and **F)** Ventral targeting event (N = 3, n = 4-5) for wild-type and *avr-14(ad1302*). Statistics: For C) Statistics for One-way ANOVA with Tukey’s test. For E) & F) Non-parametric T-test p-value: * <0.05; p-value: ** <0.001; p-value: *** <0.0001

**Video S1**: Whole-field optogenetic stimulation of freely moving worms expressing Chrimson in mechanosensory touch neurons.

The time-lapse movie shows different types of responses shown by L4-stage worms to whole-field optogenetic stimulation. This movie was recorded using a Leica M165 FC stereomicroscope equipped with a Leica MC120 camera at 2× magnification with a 5 fps acquisition speed, played at 4x speed. Stimulation was given with 560nm (540/580 range filter) light.

**Video S2**: Optogenetic stimulation of PLM combined with GCaMP3 imaging in a PVC neuron.

The time-lapse movie shows GCaMP3 fluorescence in a PVC neuron before and after 3 seconds of PLM stimulation in L4-stage worms grown in 10 mM ATR. GCaMP3 fluorescence in PVC increases after PLM stimulation. Worms grown without ATR medium are used as a control.

**Video S3**: Optogenetic stimulation of PLM combined with GCaMP3 imaging in a PVC neuron.

The time-lapse movie shows GCaMP3 fluorescence in an AVA neuron before and after 3 seconds of PLM stimulation in the L4-stage worms grown in 10mM ATR. GCaMP3 fluorescence in AVA decreases after PLM stimulation. Worms grown without ATR medium are used as a control.

**Video S4***: avr-14(-)* worms have a perturbed AVA GCaMP3 response to PLM stimulation.

The Time-lapse movie shows GCaMP3 fluorescence in an AVA neuron before and after 3 seconds of PLM stimulation in the *avr-14(-)* mutant worms. A wild-type worm is used as a control.

**Video S5**: *inx-1(-)* worms have a perturbed PVC GCaMP3 response to PLM stimulation.

The time-lapse movie shows GCaMP3 fluorescence in an AVA neuron before and after 3 seconds of PLM stimulation in the *inx-1(-)* mutant worms. Wild-type worms were used as a control.

For **Videos S2-5,** these movies were recorded on a Confocal microscope system at 60X magnification. 488nm laser was used for GCaMP3 acquisition, and stimulation was given with a 561 nm laser. The movies were acquired at 1 fps and played back 8 times faster.

**Video S6:** Gentle touch assay.

The time-lapse movie shows different types of behaviour in response to eyelash touch in the posterior part of a backward-moving worm. 1) reversal (from Wildtype), 2) pause (from *inx-1(-), unc-7(-), unc-9(-)*), 3) ignore (from *eat-4(-) inx-1(-), unc-7(-), unc-9(-)*). The movie was recorded using a Leica M165 FC stereomicroscope equipped with a Leica MC120 camera. The movie was recorded at 2.5 X magnification with 8 fps acquisition speed, played at same speed
